# Diurnal glycome dynamics in mucus dictate microbiome rhythms and infection susceptibility

**DOI:** 10.64898/2026.12.19.775060

**Authors:** Alexander R. Bennett, Kristina Thomsson-Hulthe, Mahadevan V. Subramani, Leonardo VM. de Assis, Sjoerd van der Post, Daniel Bojar, George Birchenough

## Abstract

Many biological processes exhibit day/night rhythms, yet dynamics in extended protein glycosylation remain unexplored. We present the first analysis of diurnal glycomics in the murine colon, alongside transcriptomic, and microbiome profiling, functional mucus barrier characterisation, and bacterial infection models. This identified extensive diurnal oscillations in glycan sequences and motifs, revealing a previously unrecognized layer of temporal regulation. Antibiotic perturbation, germ-free experiments, and genetic knockouts revealed distinct host- versus microbiome-dependent glycan dynamics, with altered oscillatory patterns upon microbiome depletion or manipulating glycan biosynthesis, and glycosylation-deficient mice revealed mucus glycans drive rhythmic behaviours within the microbiome. Notably, infection challenges with sialic acid-dependent pathogens demonstrated time-of-day-dependent susceptibility that depends on diurnal variation in sialoglycan abundance, which could be ablated with sialic acid-insensitive knockout bacteria. This mechanistic link between glycan rhythmicity and infection vulnerability establishes functional relevance of the diurnal glycome. Our findings reveal the intestinal glycome as a dynamic interface between host and microbial circadian rhythms, with implications for chronotherapeutic approaches to intestinal disorders and infection prevention. This work establishes temporal glycobiology as a crucial new frontier in chronobiology.

## Introduction

Circadian rhythms are a fundamental biological timing mechanism that arise from the temporal orchestration of physiological, behavioural, and molecular processes across the day/night cycle^1^. Intrinsic timekeeping systems synchronize organismal functions with environmental changes to optimize physiological efficiency and anticipate recurring phenomena^2^. Extensive research has established circadian regulation at multiple biological levels in mammals. These include genome-wide oscillations in transcription, rhythmic protein turnover, cyclical metabolic processes, and behavioural patterns^3–6^. Circadian rhythms are coordinated by a hierarchical time-keeping network, with the suprachiasmatic nucleus (SCN) entraining rhythms throughout the body via neural and hormonal cues^7^. Alongside control from the SCN, peripheral tissues modulate their own rhythms independently^8,9^. In the colon, for example, nutrients and bacterial metabolites serve as zeitgebers, fine-tuning intestinal rhythms^10,11^.

While circadian regulation of transcriptomes^12^, proteomes^13^, metabolomes^14^, and lipidomes^15^ has been extensively documented across multiple tissues, temporal dynamics of the glycome remain largely unexplored. The glycome encompasses the complete set of glycans within a biological system and represents a rapidly expanding frontier in molecular biology. Glycans are complex carbohydrates attached to proteins and lipids and constitute a critical layer of biological information that modulates numerous cellular processes^16^. Unlike genomic or proteomic content, glycans are not genetically encoded but instead emerge from the coordinated activity of numerous glycosyltransferases, glycosidases, and sugar nucleotide transporters^17^. This template-independent synthesis enables context-responsive information to be encoded with significant functional consequences. Despite this, the potential diurnal rhythms in glycosylation remains a critical knowledge gap in both glycobiology and chronobiology.

Emerging evidence suggests temporal patterns in glycosylation processes, such as circadian patterns of the nucleocytoplasmic *O*-GlcNAc modification^18^, intra-day variation of salivary glycans^19^, and rhythmic fucosylation of specific proteins^20^. Yet a study of circadian dynamics of the whole protein-linked glycome is still lacking. As further discussed below, transcriptomic studies have identified 24-hour oscillations in genes encoding glycosyltransferases and glycosidases across multiple tissues, with their expression frequently under direct or indirect control of core clock transcription factors. Alongside dynamic glycosyltransferase expression, oscillations in the activated precursors for glycan synthesis such as nucleotide sugars and metabolic intermediates may also provide further temporal constraints on glycan assembly, such as noted with *O*-GlcNAc^18^. Despite these suggestive findings, comprehensive analysis of glycan oscillations and their functional consequences has not been previously undertaken, largely due to technical challenges in high-throughput glycan analysis and the absence of computational frameworks for identifying rhythmic patterns in glycomics data.

The colon is an ideal system for investigating potential diurnal dynamics in glycobiology. The intestinal epithelium produces a protective mucus gel, composed of highly glycosylated mucin protein polymers. The primary gel-forming mucin in the mammalian colon is Muc2. Glycans on Muc2 facilitate interactions with water to produce a hydrogel, mediate intimate interactions with the colonic microbiome^21^, contribute to the biophysical and rheological properties of the mucus gel^22^ , and participate in immune effector mechanisms of the intestine^23^. Changes in the sequences of Muc2 glycans can modulate these properties in a sequence-specific manner^21,24^. Mucus has a turnover rate of approximately one hour^25^, necessitating tightly regulated glycosylation to maintain mucosal barrier integrity, and making it an ideal substrate to identify dynamic processes. Given established circadian oscillations in intestinal epithelial functions and microbiome composition, circadian regulation of the intestinal glycome represents a plausible but unexplored mechanism underpinning dynamic host/microbiome interactions.

In this study, we present the first comprehensive characterization of diurnal dynamics in the intestinal mucus glycome, integrated with parallel tissue transcriptomic, and microbiome analysis, as well as functional profiling of the mucus gel. Sampling mice across the light/dark cycle, we established a temporal atlas of intestinal glycan structures and evaluated their rhythmicity using novel computational approaches adapted for glycomics data. We identified robust oscillations in specific glycan structures and motifs, with patterns that correlate with rhythmic expression of corresponding glycosyltransferases. Through antibiotic perturbation, germ-free mouse experiments, and genetic knockouts of glycogenes, we distinguished host-autonomous versus microbiome-dependent glycan rhythms, revealing a complex interplay between intrinsic diurnal programs and microbial influences. Critically, we demonstrated the functional relevance of these oscillations by showing that time-dependent susceptibility to sialic acid-targeting pathogens is dependent on diurnal variations in sialylated glycan abundance. These findings establish diurnal glycobiology as a crucial new dimension in chronobiology research, with substantial implications for understanding temporal aspects of host-microbe interactions and developing chronotherapeutic approaches to intestinal disorders and infections.

## Results

### The Colonic Mucus Glycome Exhibits Diurnal Oscillations

One of the richest sources of protein-linked glycans in mammals are mucosal surfaces such as the colon. Goblet cells in the colon produce the highly glycosylated mucins that constitute the mucus gel. The colonic mucus gel undergoes a continuous turnover, with an estimated replenishment rate of one hour^25^, which therefore makes it an ideal substrate to study dynamic processes. We therefore hypothesized that if glycosylation processes are under circadian influence, this would materialise as rhythmicity in the colonic mucus glycome.

To investigate the extent, regulation, and function of the circadian glycome, we designed a multi-omics study of the mouse colon. Our study includes conditions to disentangle host (genetic knockouts of glycogenes) and microbial (antibiotics, germ-free mice) contributions to glycome dynamics (Fig. 1A). We have focused on protein-linked glycans, especially mucin-type *O*-glycans. To sequence and quantify glycans we performed mass spectrometry-driven glycomics, profiling 88 glycan sequences over a 48-hour timeframe (sampling every six hours with five replicates, total N = 45 per experiment/condition, unless otherwise stated; Table control_glycomics_soluble, Table control_glycomics_insoluble). We mainly find core 1- and core 2-based *O*-glycans in the colonic mucus glycome, as well as some core 3- and core 4-based *O*-glycans, and many well-known motifs or substructures (Fig. 1B), such as the Sd^a^ antigen, H-type antigens, and a high degree of sulfation.

**Figure 1:**
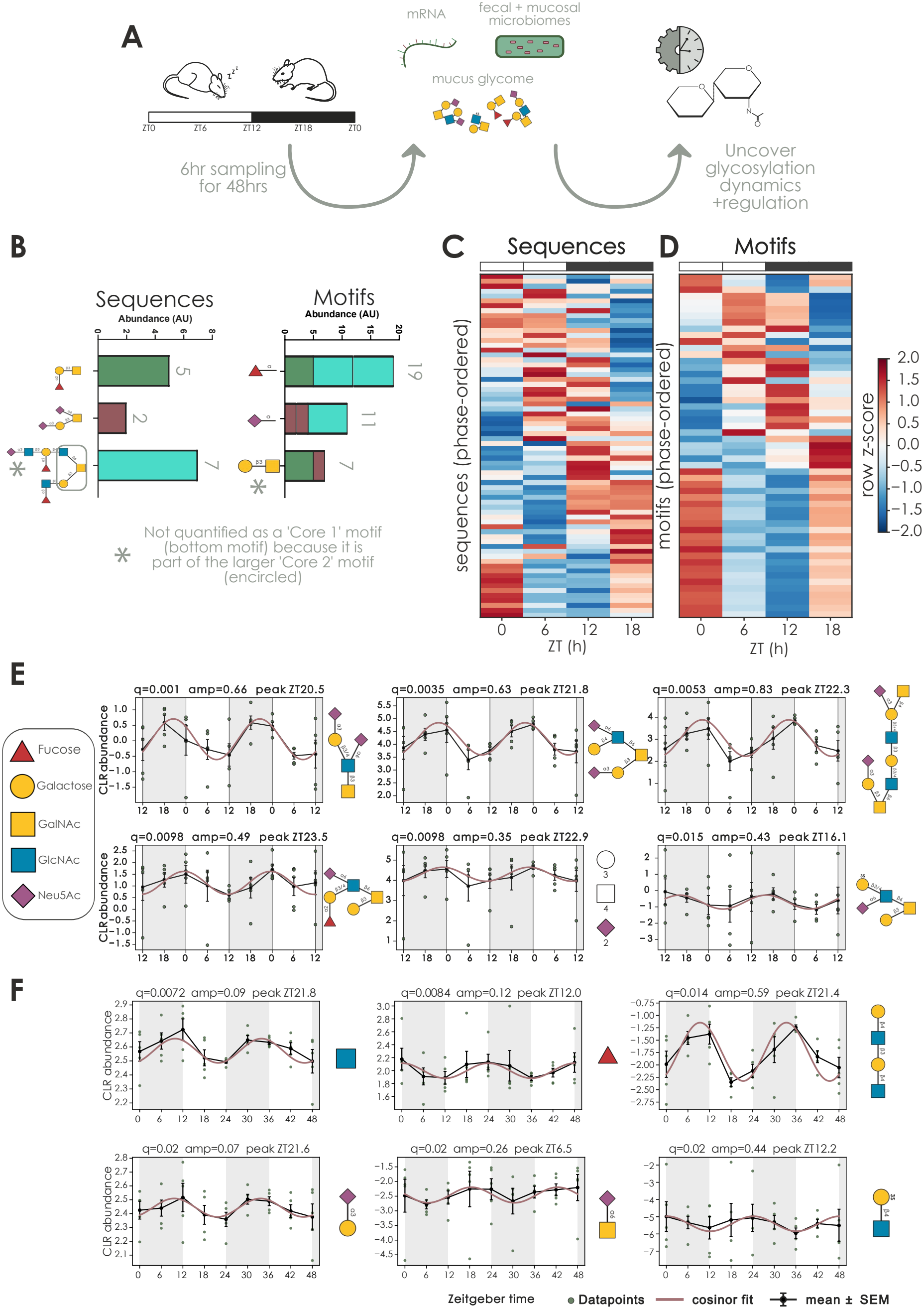
The colonic mucus glycome is rhythmic in sequences and motifs. **A)** Overview of the study. **B)** Schematic description of how motifs are quantified. **C-D)** Overview of the rhythmic glycome. Shown is a phase-ordered heatmap (z-scored CLR abundances) of glycan sequences (C) or motifs (D) from colonic mucus glycomics data. **E-F)** Representative rhythmic glycan sequences (E) and motifs (F) in healthy colonic mucus. Shown are individual datapoints as scatter, a line plot with standard deviation error bars, and a fitted sinudsoidal model for a 24-hour period. All glycans in this work have been drawn with GlycoDraw^26^ and adhere to the Symbol Nomenclature For Glycans (SNFG). n = 5 mice per timepoint. Models fitted using a cosinor framework.

To analyse diurnal glycomics data, we first adapted current state-of-the-art methods such as dryR^27^ to this new data type by incorporating glycan-specific data processing and motif-level analysis of rhythmicity across individual sequences^28^ (Fig. S1), resulting in the first glycomics-specific rhythmicity analysis platform. Both glycan sequences and motifs contained a strong diurnally rhythmic signature in this analysis (Fig. 1C-D). This dynamic information content of the glycome suggests an intriguing role in temporal processes. Rhythmic glycans spanned a large degree of sequence diversity with fucosylated, sialylated, and sulphated structures (Fig. 1E). Further, motif-level analysis also revealed extensive and robust cyclical signals (Fig. 1F), suggesting regulation of individual sequences is coordinated to produce emergent glycome-wide dynamics in terminal epitopes. Examples include terminal modifications, such as general fucosylation, α2-6 linked sialylation, as well as internal motifs, such as the PolyLacNAc structure (Fig. 1F).

Among seventeen rhythmic glycans (q<0.05) in our cohort, thirteen peaked in abundance during the dark phase, which is noteworthy given that most murine glycomics studies sample mice during the day. While extended motifs such as PolyLacNAc or the i-antigen follow this trend, the abundance of core 1 motifs, conversely, peaked during the light phase. This could suggest that large, branched glycans are favoured during the active phase (dark) and comparatively smaller, less-complex sequences dominate during the inactive period (light). Interestingly, we observed anti-phase rhythms between the abundances of *O*-glycan core structures. Especially at ZT12, when the dominant ‘Core 2’ motif is relatively low in abundance, compensatory increases are seen in the abundance of ‘Core 1’ within the glycome, describing an anti-phase rhythm (Δφ = +11.55 h [10.51, 12.67]). As the core sequences are proximal to the Muc2 protein, and typically less exposed to bacterial degradation, this strongly suggests dynamics in glycan synthesis by goblet cells.

We emphasise that 15.4% of glycan sequences (and 37.7% of motifs) exhibit rhythmicity in the colon, compared to the rhythmic content of the transcriptome (15.0%), the microbiome (8.6% mucosal, 16.5% faecal), and proteome (2.7%) in our study. This seemed to indicate that the glycome exhibited one of the strongest circadian signatures of any omics layer. To quantify this, we performed molecular-timetable predictor analyses with each omics layer, asking whether the ZT values of new samples or new timepoints could be accurately predicted based on the rhythmic molecular features. This revealed the glycome, especially glycan motifs, to be almost on par with the gold standard of the transcriptome (Fig. S2A), despite containing orders of magnitudes fewer features.

Since the glycans of Muc2 are produced by goblet cells and degraded by bacteria, we hypothesised that our observed glycome dynamics are the product of a combination of (i) daily rhythms in glycan synthesis by goblet cells (i.e., host-intrinsic as well as microbiome-induced regulation) and (ii) dynamics in the degradation of produced glycans by the microbiome and resolved to test their relative contributions in experiments described below.

### Multi-Omics Integration Reveals Coordinated Regulation of Glycan Rhythmicity

To understand what regulatory processes give rise to the observed glycome dynamics, we next turned our attention to our collected transcriptomics and microbiome data. These samples were matched with our glycomics analyses, being collected alongside mucus samples from the same mice and timepoints. We hypothesised that mucus glycome dynamics arise from the combined influence of the host (circadian-clock driven behaviour of goblet cells) and the microbiome (direct effects of glycan hydrolysis, indirect influence on colonic epithelium) and endeavoured to understand the relative contributions of either mechanism. To explore the host-intrinsic mechanisms, we first identified goblet-cell enriched transcripts from a colonic single-cell transcriptomics dataset^29^, to guide the analysis of our circadian bulk-RNA sequencing data from the colonic epithelium. This allowed us to identify 251 goblet-cell enriched transcripts which also showed daily rhythmicity, such as B3gnt6, and again identified *O*-glycosylation as the most strongly enriched process associated with circadian transcripts in goblet cells (Fig. 2A)^30^. This corroborates recent work profiling the glycosylation machinery at the transcript level in goblet cells lacking the *Bmal1* transcription factor^31,32^.

**Figure 2.**
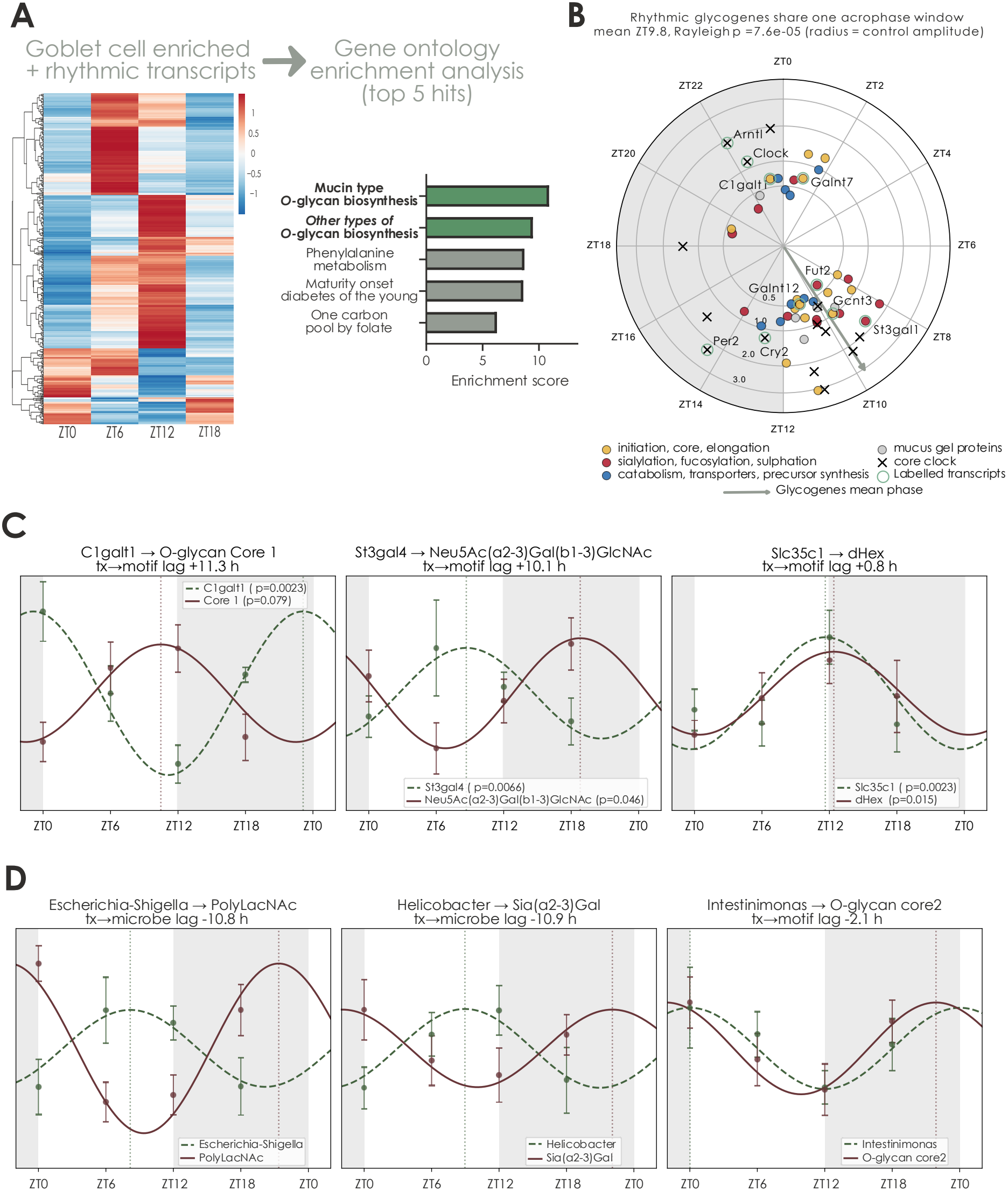
Multi-omics analyses reveal host and microbe associations with mucus glycome dynamics. **A)** Goblet cell-enriched transcripts indicate rhythmic glycosylation control. Shown is a phase-ordered heatmap of rhythmic glycogenes as well as a GO term enrichment analysis on these rhythmic glycogenes^30^. **B)** Rhythmic glycogenes share a common acrophase. Shown is a polar plot of all rhythmic glycogenes, with acrophase as the angle and cosinor amplitude as the radius (grey sector, dark phase; arrow, mean phase vector), with rhythmic core clock genes marked for reference. Colour indicates the molecular process to which they belong. **C)** Host-driven glycan motif rhythmicity. For representative examples of matching glycan motifs and their synthesizing glycosyltransferase (independently significant for both glycan motif and transcript), as well as the mean values with standard deviation error bars. Samples collected over 48-hours are visualised with a 24-hour period. **D)** Microbe-glycome co-regulations during the day. Similar to (C), we filtered for independently significantly rhythmic taxa and glycans/motifs.

In general, we observe glycosylation-relevant transcripts to share a common acrophase toward the end of the light-phase (Fig. 2B). Specifically, the 51 rhythmic glycogenes cluster at mean ZT9.8 (Rayleigh p = 7.6e-5), with 67% falling in ZT6–14 versus 45% of the rhythmic transcriptome, and only 14% in the ZT20–24 antiphase cluster that holds 35% of background rhythmic genes. This strengthens our findings from the last section that the murine colonic mucus glycome peaks in the night. We note that this clustering of glycogene peaks is in-phase with the PAR-bZIP/D-box arm of the clock system (Dbp ZT9.4, Ciart ZT9.5, Tef ZT10.9, Hlf ZT11.1), rather than with Bmal1 (ZT22.1) or Per2 (ZT14.4).

We investigated fucosylation as one example case of host regulation. In our transcriptomics data, we observe rhythmic, in-phase expression of both *Cry2* and *Slc35c1*- a GDP-fucose transport channel (Fig. S3A). This is notable as in humans SLC35C1 and fucosyltransferase enzyme FUT2 are predicted to share a promoter with clock genes CRY2 and DBP, respectively (DOI: 10.1101/gr.276766.122). Further, the fucosyltransferases similarly exhibit rhythmic, in-phase expression for *Fut1*, *Fut4*, and *Fut10* (Fig. S3B). This concerted effort, driven by the regulation of the circadian clock, may drive the rhythmic abundance of the H-antigen (Fucα1-2Gal), or contribute to rhythmicity in glycans such as Fucα1-2Galβ1-3(Neu5Acα2-6)GalNAc (q = 0.037). When combined with earlier work that showed that Fucα1-2Gal motifs on the protein NCAM in murine neurons are rhythmic in their abundance, which could be ablated by knocking out *Clock*^33^, this evidences a role for the molecular clock in driving diurnal fucosylation dynamics.

Following up on this link between the glyco-transcriptome and glycome in a circadian setting, we next searched for other pairs that could indicate host-regulation. Here, it is important to keep in mind that the transcriptome and glycome are separated by phase differences, due to delays in translation, glycosylation and secretion processes. Therefore, we first gathered rhythmic glycosyltransferase transcripts known to be enriched in goblet cells, and the motifs they are known to synthesize. This revealed an interesting pattern where enzymes synthesising core elements of glycan sequences (Fig. 2C) were in antiphase of their cognate motifs, while enzymes producing terminal modifications (Fig. S3D) showed a range of phase relationships with corresponding motifs. Furthermore, *Slc35c1* which transports GDP-Fucose into the Golgi to be added to glycan polymers showed an in-phase relationship with the total amount of mucosal fucose (Fig. 2C). Delays in transcript/motif pairs could reflect differences in precursor availability, substrate abundances and protein turnover. We note that terminal modifications are carried about by large enzyme families, whereas core transferases are conducted by single enzyme species; it is possible that substrate abundance is the key regulatory mechanism underlying core-structure synthesis, whereas the large terminal-modification families facilitate enzyme-specific regulation of glycan synthesis.

We also observe the well-established diurnal dynamics in the colonic microbiome^34^ in our data and hypothesise that some of the glycome dynamics could be driven by the microbiome, rather than truly intrinsic circadian host processes^35^. Therefore, we next searched for co-cycling pairs of microbes and glycans/motifs. Intriguingly, we observe anti-phase dynamics between *Shigella* and the PolyLacNAc sequence in the mucus (Fig. 2D). PolyLacNAc in the mucus is suggested to act as a decoy receptor and scavenge Shiga toxin before it can bind to PolyLacNAc sequences on the Gb3 glycolipid and enter cells^36^ . We also observe antiphase dynamics between Helicobacter and Neu5Ac(a2-3)Gal, where again the motif has been reported to prevent *H. pylori* binding cell-surface receptors^37^. In both of these cases, we suggest the anti-phase motif within the mucus may limit the ability of the bacteria to colonise and replicate at the epithelial surface or spread into the faeces via fluid secretion. *Intestinimonas*, on the other hand, is a commensal without any reported capacity to degrade host-glycans, instead preferring dietary fibres^38,39^. We note that it’s most abundant at ZT0, at the end of the active phase for mice and when the core 2 motif is most abundant. This phase possibly reflects i) the time at which there is most dietary fibre accessible to the microbiome and ii) the time at which the glycome is most diverse, with this complexity making it more ‘inaccessible’ as a carbon source for bacteria. These dynamics suggest two hypotheses are possible: with either the glycan constituents providing a feedstock for the microbes, the abundance of which drives microbial dynamics; or the microbiota oscillating in response to some other parameter (such as diet) and directing changes in glycosylation behaviour of the host. We note that these are not mutually exclusive phenomena.

Given our identification of a strong diurnal signature in the glycome (Fig. 1D), we next asked whether we could predict glycome elements (glycans or motifs) from omics data at earlier timepoints. We included transcriptomics, mucosal microbiome and faecal microbiome data in this analysis. Surprisingly, while the circadian phase itself predicted motif abundances reasonably well, no other omics layer was able to predict glycan or motif abundances (Fig. S2), which could in part be driven by an entanglement of host vs microbe influences on the circadian glycome, or the complex combination of protein and metabolic agents that underpin glycan synthesis. We suggest this motivates the explicit measurement of the glycome in circadian studies, since its information cannot be derived or extracted from other omics layers. Given the associations of both the transcriptome and microbiome to the mucus glycome, we next endeavoured to explore their relative contributions to glycome dynamics.

### Distinguishing Host and Microbiome Contributions to Glycan Oscillations

To explore these relative contributions of the host and the microbiome to the glycome dynamics observed in homeostasis, we pursued two different strategies. For a more abrupt perturbation, we treated mice with antibiotics (ABX), and we also performed experiments with germ-free (GF) mice that have adapted to a depleted microbiome (Fig. 3A). Both approaches resulted in a depleted and non-rhythmic microbiome (Fig. 3B).

**Figure 3.**
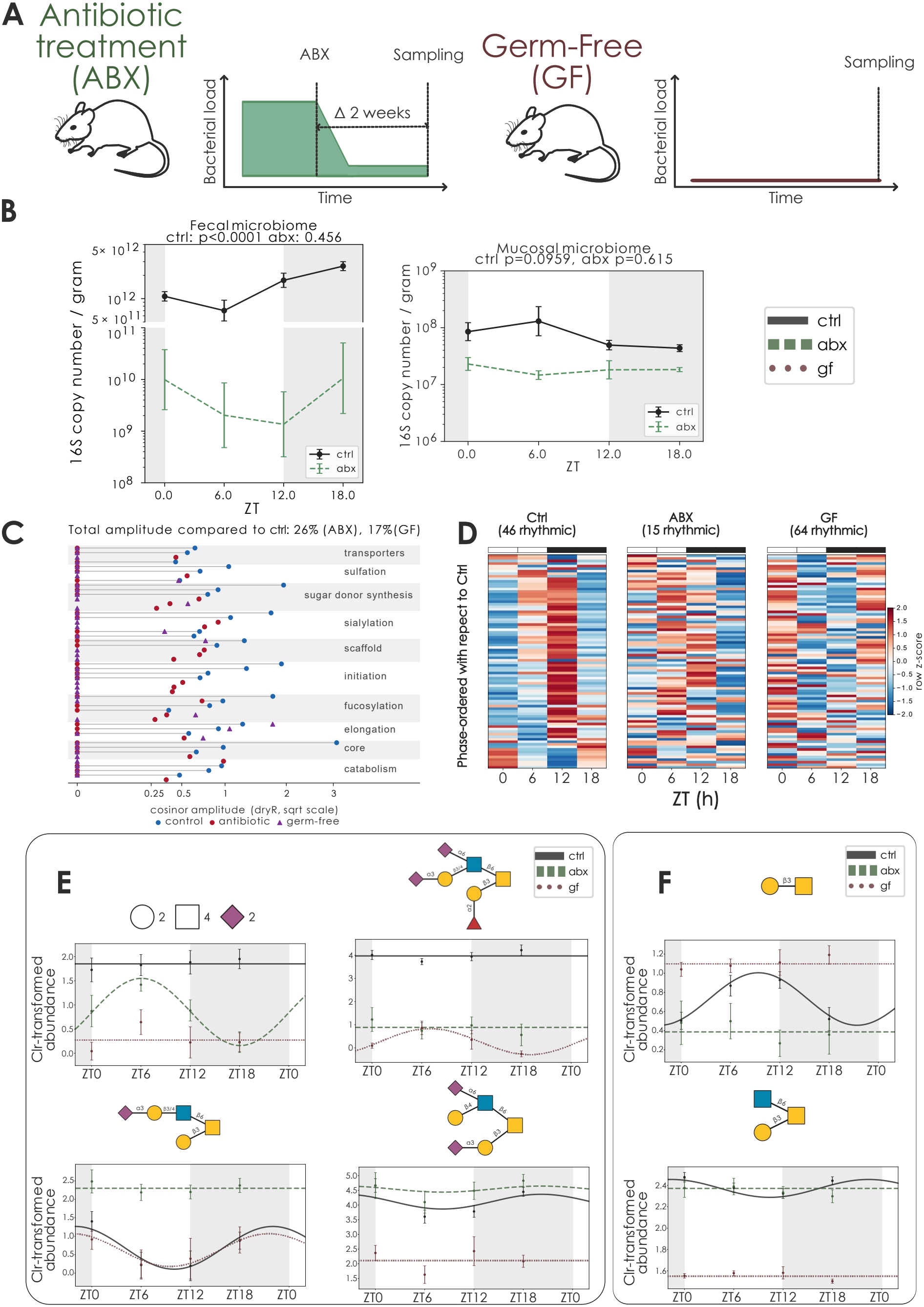
Microbiome perturbations alter the circadian glycome. **A)** Overview of perturbing the microbiome transiently (antibiotics) or long-term (germ-free mice). **B)** Total microbiome load changes during the day. For both faecal and mucosal microbiome data, we show the microbiome abundance via 16S copy numbers per gram as a line plot with standard error during the 48-hour period. **C)** Microbiome perturbation alters glycogene rhythms. For all rhythmic glycogenes in control, antibiotic-treated, and germ-free mice we show the average expression of rhythmic glycogenes (z-score normalised) during a 12-hour light/dark cycle (n = 10-15 mice per timepoint). **D)** The expression of glycogenes rhythmic in at least one condition are visualised for all conditions. Transcripts are ordered based on their phase in control conditions, indicating how phase is altered in ABX or GF conditions. **E-F)** Antibiotics treatment changes the rhythmicity of glycan sequences (D) and motifs (E). n = 45 in control and antibiotics experiments and 43 in germ-free. Differential rhythmicity performed with DryR^27^.

During ABX treatment, we continued to observe fluctuating microbial abundance in the faeces (Fig. S4A). Sequencing revealed this was due to blooms of rapidly expanding *E. coli,* likely occurring between times when mice consumed antibiotics from their drinking water. We note that previous circadian studies using ABX treatment have not tracked the abundance of the faecal microbiome over time during their experiments^40,41^, and we highlight this as an important factor to record in such studies. To determine the effects of these *E. coli* blooms we compared our glycomics profiles when mice were separated either based on total 16S abundance (high/low load) or were randomly mixed (controlling for ZT). Reassuringly, we detected no significant difference between the load-ordered or randomly mixed data, which indicates the transient *E. coli* blooms had no effect on the glycomics profile we quantified (Fig. S4F), and that the differences we observe between control and ABX conditions reflect microbial composition rather than microbial load.

As the microbiota was largely stable on our models, we theorised that the dynamics observed in these microbiome-depleted conditions would be primarily driven by the host’s glycosylation processes and not due to time-of-day dependent differences in microbial degradation, allowing us to disentangle the regulation of the circadian glycome. Nevertheless, this further motivated our GF experiments where all microbial signatures are ablated. It also interestingly indicated that it is the taxonomic complexity of the microbiome, and not its absolute size, which seems to modulate the colonic mucus glycome.

We then quantified the overall faecal microbiome, which displayed the expected dynamics in total bacterial abundance; and the mucosal microbiome in the distal colon of mice, which did not oscillate in their total abundance (Fig. 3B). Both pools of microbes, however, contained individually rhythmic taxa. Our glycomics results evidence the mucus gel is a dynamic niche, which is reflected by the oscillating mucosal microbiome composition, and that the tissue-associated mucus gel can only support a microbial community of fixed size and is saturated at most times during homeostasis.

As expected, we observed widespread reprogramming of the molecular clock upon microbial depletion^42^. In antibiotics-treated mice 13/17 rhythmic clock transcripts showed lost or altered rhythmicity, and this was even more pronounced in germ-free mice where 17/17 displayed differential rhythmicity. It is therefore unsurprising we also observed altered dynamics in glycogenes. Among antibiotics-treated mice 35/69 glycogenes exhibited differential rhythmicity and this increased to 48/69 in the germ-free cohort. Differences between antibiotics and germ-free cohorts may reflect dynamics in the activity of residual microbiota in the antibiotic-treated colon. In both cases, the retention of rhythmicity among some glycogenes following microbial depletion (and clock perturbation) suggests other factors, such as diet, may be involved in regulating glycome dynamics. Interestingly, the core 1 synthase *C1galt1* is rhythmic in control mice and in-phase with *Clock* but, upon microbial depletion, becomes arrhythmic. This suggests a mature microbiome is required to couple *C1galt1* expression to the transcription-translation feedback loop (Fig. S4B).

We observe robust glycome shifts following microbiome perturbation when all timepoints are aggregated (Fig. S4C). Following ABX treatment, we observe differential abundance in 68/79 sequences (86%) and 55/55 motifs; and in GF conditions 72/89 sequences (81%) and 55/56 motifs (98%) are differentially abundant. These widespread changes reflect the presence/absence of many glycan sequences between conditions, indicating the mucus glycome as a whole is very responsive to dynamic remodelling. Additionally, a principal component analysis of non-sulphated motif abundance revealed that the antibiotic-treated and germ-free glycomes cluster separately from the control glycome, indicating similar changes in glycome composition occur in both models of microbial depletion (Fig. S4C).

In spite of these major differences in expression among the conditions, we report more limited differential rhythmicity. Filtering out sequences that were found in less than 25% of samples, we observe differential rhythmicity in 3/57 sequences (5%) and 13/53 motifs (25%) when comparing control and ABX (in GF: 3/62 sequences (5%) and 19/54 motifs (35%)). Though these results are less than expected, considering the differential abundance results described above, we suggest: i) our experimental design (six hour resolution, compared to the more standard four hours) may cause our experiments to be underpowered for modelling temporal signals, and ii) our analysis pipeline necessitates the removal of sequences occurring in less than 25% of samples (to ensure FDR control), which filters out some of the ‘more differential’ glycome elements before we make rhythmicity comparisons.

Nevertheless, in the antibiotics-treated cohort we observed a loss of rhythmicity in the core 1 and core 2 motifs (Fig. 3D). While we observed a loss of rhythmicity in some sialic acid-containing sequences (Fig. 3E), the sialic acid and fucose motifs (i.e., overall sialic acid and fucose abundance) were arrhythmic in both conditions according to our dryR analysis. This was unexpected, as we anticipated the microbiome to predominantly regulate the terminal residues of glycans, which are most exposed to hydrolysis and metabolism by bacteria. Core motifs of glycan polymers are proximal to the protein and not immediately accessible for degradation by bacteria. These observations were corroborated in our germ-free conditions, however, where we again saw a loss of rhythmicity of the core 1 and 2 motifs, and altered dynamics in some sialic acid-containing sequences (Fig. 3F). Although total sialic acid did not show altered rhythmicity, we did detect a gain of rhythmicity in the Disialyl-Lewis-C motif (Fig. 3H), suggesting that microbial depletion did influence the dynamics of specific sialo-glycans.

These associations suggest that the colonic microbiome drives the homeostatic dynamics we observe in mucin-glycan core sequences and may drive rhythms in sialylated sequences in the colonic mucus glycome. Although this does not appear to generalise to all sialylated sequences, together with our transcriptomic analyses we suggest that the dynamics of sialic acid glycans are more closely associated with the microbiome, while fucosylated dynamics appear to be coordinated intrinsically, as they show less perturbation following microbial depletion. We also note that the glycomes of ABX and GF mice are more comparable to one another than to the control group, with only eight differentially rhythmic motifs between them.

We also observed altered PolyLacNAc rhythmicity in both conditions (Fig. 3I). Although it is not possible to determine exact quantities with our methodologies, we observed an increase in the relative abundance of PolyLacNAc in ABX and GF conditions (Fig. S4D). This motif is considered to be easily metabolised by the microbiome^43^. It is possible that an increased abundance of PolyLacNAc reflects an attempt by the host to encourage the growth of a healthy microbiome in depleted conditions. Similarly, we observe a decrease in the relative abundance of core 2 in GF mice, with a corresponding increase in the abundance of core 3 and core 4 glycans (>4x increase compared to control) (Fig. S4E, F), which are typically a relatively minor fraction of the colonic mucus glycans. We postulate that the increase in core 3 and core 4 glycans may be an attempt by the host to increase microbial diversity by diversifying available carbohydrate substrate for bacterial utilisation and highlight these curious observations as warranting further study.

### The mucus glycome modulates microbiome dynamics

The microbiome is known to coordinate rhythmic behaviour in the colon^40^ and we have confirmed that these findings extend to the glycome and glycosylation machinery at the transcriptional level. In turn, the host has multiple mechanisms to modulate microbiome dynamics^41,44,45^, and we postulated that the mucus glycome may also drive microbiome behaviours. We therefore employed genetically manipulated murine models of altered colonic mucus glycosylation. Given that core 1-derived structures are the major constituent of the distal colonic mucus^46^, and appear most responsive to microbial depletion, we in turn endeavoured to understand how the microbiome responded to altered production of core 1 glycans.

Here, we studied a C1galt1^fl/fl^-Villin^Cre^ mouse model (C1galt1^ΔIEC^), in which intestinal epithelial cells are unable to synthesise the core 1 structure, which is also strictly required for core 2 structures. (Fig. 4A). Given the intimate associations between microbial taxa and specific glycan linkages^47^, we expected that removing rhythmic elements of the glycome would in turn dampen circadian rhythms of associated bacteria. As expected, we observed widespread changes in the glycome of C1galt1^ΔIEC^ and C1galt1^fl/fl^ littermate controls. Of 114 sequences we quantified, 51 were detected in at least 25% of samples (with control and knockout mice combined) and used for a differential analysis. All 51 sequences showed statistically significant changes in abundance between the two genotypes (Fig. S5A), and 51 of 53 motifs were differentially abundant, confirming our model exhibited a markedly altered glycome in the mucus of the distal colon (Supplementary Table 5A).

**Figure 4.**
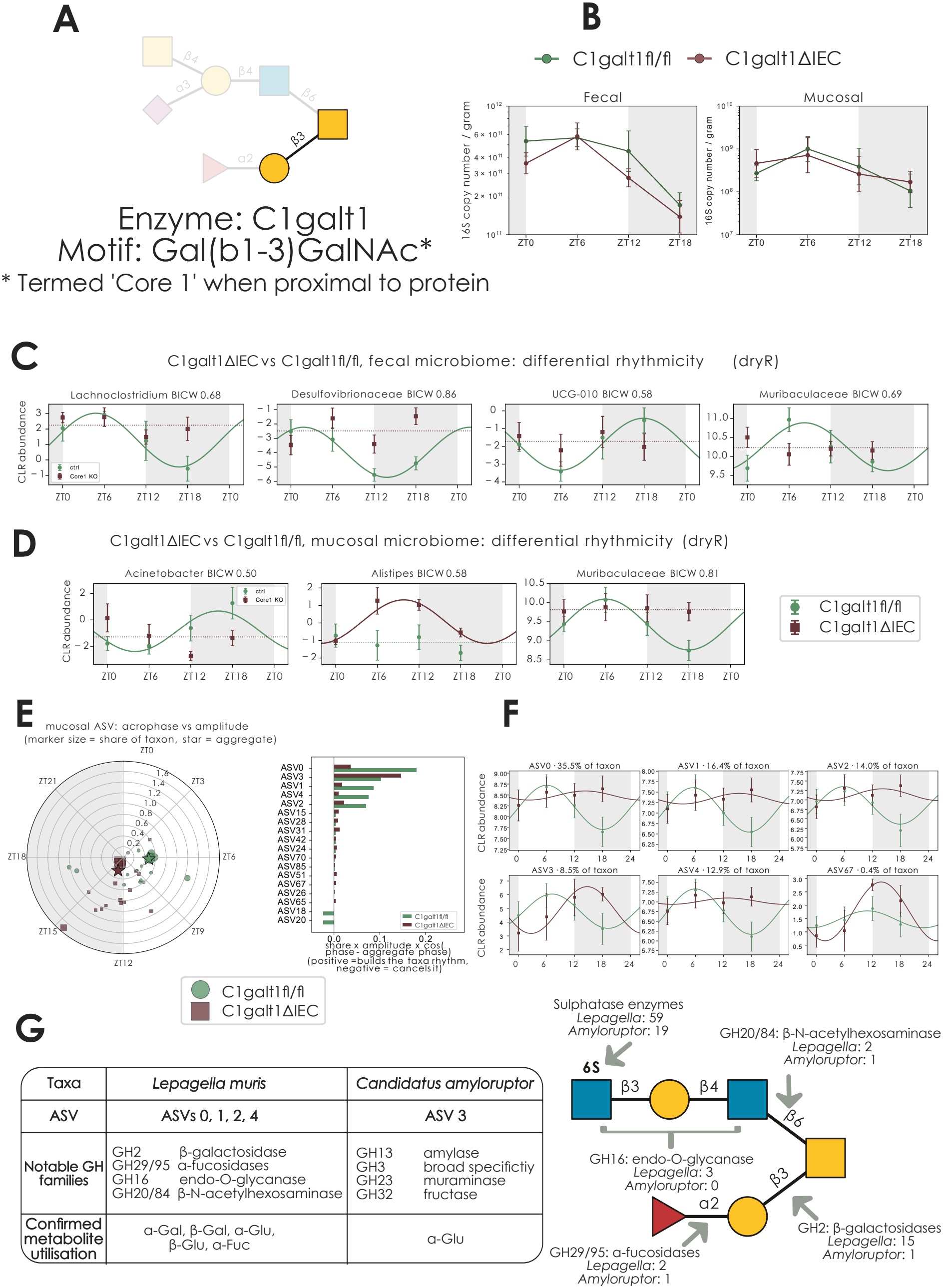
Glycogene knockouts alter the circadian glycome and the microbiome. **A)** Overview of *O*-glycan biosynthesis steps perturbed by experimental knockouts. **B)** Total microbiome load changes during the day, for both faecal and mucosal microbiome data from littermate C1galt1^fl/fl^ Villin^Cre-^ (Control) and C1galt1^fl/fl^ Villin^Cre+^ (Knockout) mice. We show the abundance of 16S copy numbers, as determined by qPCR with a universal 16S primer, as a line plot with standard error during the 24-hour period. **C-/D)** Differentially rhythmic genera in the faeces (C) and mucus (D) of knockout and control mice. **E)** The contribution of each amplicon sequence variant (ASV) to the total signal of the predominant *Muribaculacae* genus. Calculated as amplitude*cost(Δphase), where Δphase is the difference between ASV and genus-level phase and the dynamics of rhythmic *Muribaculacae* ASVs compared to the genus-level signal. **F)** Dynamics observed in individual 16S ASVs in the mucosal compartment on control and knockout mice. The C1galt1^fl/fl^ Villin^Cre+^ and C1galt1^fl/fl^ Villin^Cre-^ mice were collected during non-consecutive 24-hour periods and aggregated based on ZT for analysis and visualisation. **G)** Metagenomics revealed the dominant *Muribaculaceae* family was largely composed of two species, the carbohydrate active enzymes present in the metagenome-assembled genomes were predicted using dbCAN and the primary glycosylhydrolase families present in the genomes suggested that while Lepagella muris was equipped to metabolise mucin-derived glycans, Candidatus amyloruptor favours degrading starch. (n = 22-28 mice for all experiments)

The transcriptome of C1galt1^ΔIEC^ mice showed 2,429 transcripts gaining rhythmicity, 257 losing rhythmicity and 181 altered rhythms. An ontological enrichment of these genes (Fig. S4D) revealed that cholesterol biosynthesis was the major biological process dysregulated in C1galt1^ΔIEC^ mice. This may reflect changes in the behaviours of the microbiome or underpin links between metabolism and glycosylation at the cellular level. When focusing on glycogenes, we observed 21 transcripts showed differential rhythmicity in C1galt1^ΔIEC^ mice. Transcripts which showed a loss of rhythmicity in C1galt1^ΔIEC^ mice include a clock gene, Npas2, which is known to associate with microbial dynamics and Gcnt3, the core 2 synthase which produces the dominant glycan core sequence in the distal colonic mucus. Others gained rhythmicity, such as two mucins, Muc3 and Muc13, which are membrane-associated, produced by enterocytes, and may compensate for reduced mucus gel barrier function, as well as three enzymes responsible for elongating mucin glycan polymers, B3galt1, B4galt1, and B4galt3, which may reflect the increased abundance of shorter glycans in knockout mice (Fig. S4E). These results indicate the loss of core 1 glycosylation on the mucus has consequential effects on glycosylation processes, barrier component expression and clock function in the colonic epithelium.

Despite the extent of glycome shifts, we did not observe changes in the overall abundance of bacteria in the faeces or mucus (Fig. 4B) of C1galt1^ΔIEC^ mice compared to C1galt1^fl/fl^ littermates. However, the composition of the microbiome was significantly altered. We observed statistically differential dynamics in 4/90 faecal (Fig. 4C, one rhythm retained) and 3/67 mucus genus-level taxa (Fig. 4D, two lost, one gained, with 15 retained rhythms). While these represented a relatively small number of the total taxa observed, the altered taxa represented a large fraction of the detected microbiome, accounting for an average of 45.5% of total 16S reads in both faecal and mucus samples of control mice, and 49% in KO mice. The vast majority of rhythmic taxa (99%) mapped to a single unclassified *Muribaculacae* genus, which accounted for between 43-50% of all 16S sequence reads. Amplicon sequence variant (ASV) level decomposition of this genus identified five abundant ASVs (ASV0-4) that contributed most of the dynamic signal in this taxonomic group, and many ASVs showed altered phase in C1galt1^ΔIEC^ mice (Fig. 4E), though not all of these ASVs exhibited differential rhythmicity in the C1galt1^ΔIEC^ mice (Fig. 4F). Notably, ASV67, while only a minor part of the overall *Muribaculacae* abundance, gained rhythmicity in the mucus and lost rhythmicity in the faeces of C1galt1^ΔIEC^ mice, suggesting that these two niches are distinct. Overall, these results pinpoint the important role of the mucus glycome in determining colonic microbiome composition and dynamics.

Interestingly, we noted that the five *Muribaculaceae* ASVs contributing the most to genus-level rhythmicity displayed divergent responses to C1galt1 deletion, with one highly related group comprising ASV0/1/2/4 (99.45% sequence identity) losing rhythmic behaviour in C1galt1^ΔIEC^ mice, whereas ASV3 (85.91% sequence identity to ASV0/1/2/4) maintained rhythmic behaviour in both host genotypes. We hypothesised that this difference could be linked to the metabolic potential of each group and thus conducted shotgun metagenomics profiling of faecal DNA. Mapping 16S ASV sequences onto metagenomically assembled genomes (MAGs)identified two representative taxa, *Lepagella muris* (ASV0/1/2/4) and a species of *Candidatus amyloruptor* (ASV3) (Fig. 4G). Comparison between representative MAGs with the dbCAN database^48^ indicated that *Lepagella muris* possessed a wide array of glycosylhydrolase enzymes, with a total of 371 carbohydrate-active enzymes (CAZymes) and sequences from 51 distinct glycosylhydrolase-enzyme (GH) families. These include 15 GH2 enzymes (β-Galactosidases) along with α-Fucosidases and β-N-acetylhexosaminidases that have the potential to degrade mucin O-glycans. *Candidatus amyloruptor* on the other hand, while containing a large number of potential CAZyme proteins (188) had members of fewer GH families (20) and is reported as an effective starch degrader^49^, supported by the presence of 21 GH13 family enzymes. We suggest the CAZymes produced by either taxon evidence a preference for metabolising mucin-derived glycans for *Lepagella* and dietary fibres for *amyloruptor*, and this is reflected in their respective loss and retention of rhythmicity in C1galt1^ΔIEC^ mice (Fig. 4G).

### Characterising functional dynamics in the mucus barrier

Our data showed that colonic mucus glycome rhythmicity had a strong impact on microbiome composition. Prior studies have linked microbiome composition to mucus barrier properties^50,51^ and more recently have characterised time-of-day dependent differences in the thickness of the mucus and proximity of bacteria to the epithelium ^31,32,40^. Notably, these studies have utilized histology-based measurements, which evidence suggests largely quantifies the proximal colon-derived faecal-associated mucus rather than the local distal colonic tissue-associated mucus layer. Furthermore, histology does not allow quantification of metrics such as bacterial penetrability and mucus growth rate to be measured. To this end, we utilized an *ex vivo* system for the analysis of mucus barrier properties in live colonic tissues^52^ (Fig. S6A-C). This allows us to functionally contextualise the changes we have observed in the tissue-mucus glycome with protective characteristics of the tissue-associated mucus layer. We also assessed how antibiotic treatment alters mucus dynamics, possibly reflecting changes in host-microbiome interactions.

Using fluorescent lectins (SNA, UEA-I), fluorescent bacterial-sized beads, and confocal microscopy (Fig. 5A), we assessed changes in the thickness, penetrability and growth rate of the mucus gel covering the colonic epithelium (Fig. 5B-D). None of these mucus properties exhibited light/dark dynamics under normal conditions; however, the thickness of the mucus layer became rhythmic following antibiotic-treatment (Fig. 5B). We also observed shifts in the localization of the SNA lectin, binding the rhythmic Sia(α2-3)Gal motif (Fig 2D), among mucus layer substructures over the day/night cycle that were altered by antibiotic treatment. SNA predominantly stained the crypt plumes during the dark phase, and the intercrypt mucus during the light phase, whereas localization was restricted to the intercrypt mucus after antibiotic exposure (Fig. S6D). This suggests that distinct elements of the mucus layer, and the goblet cell subpopulations that produce them, may exhibit different diurnal dynamics in mucin glycosylation and responsiveness to microbiome depletion.

**Figure 5.**
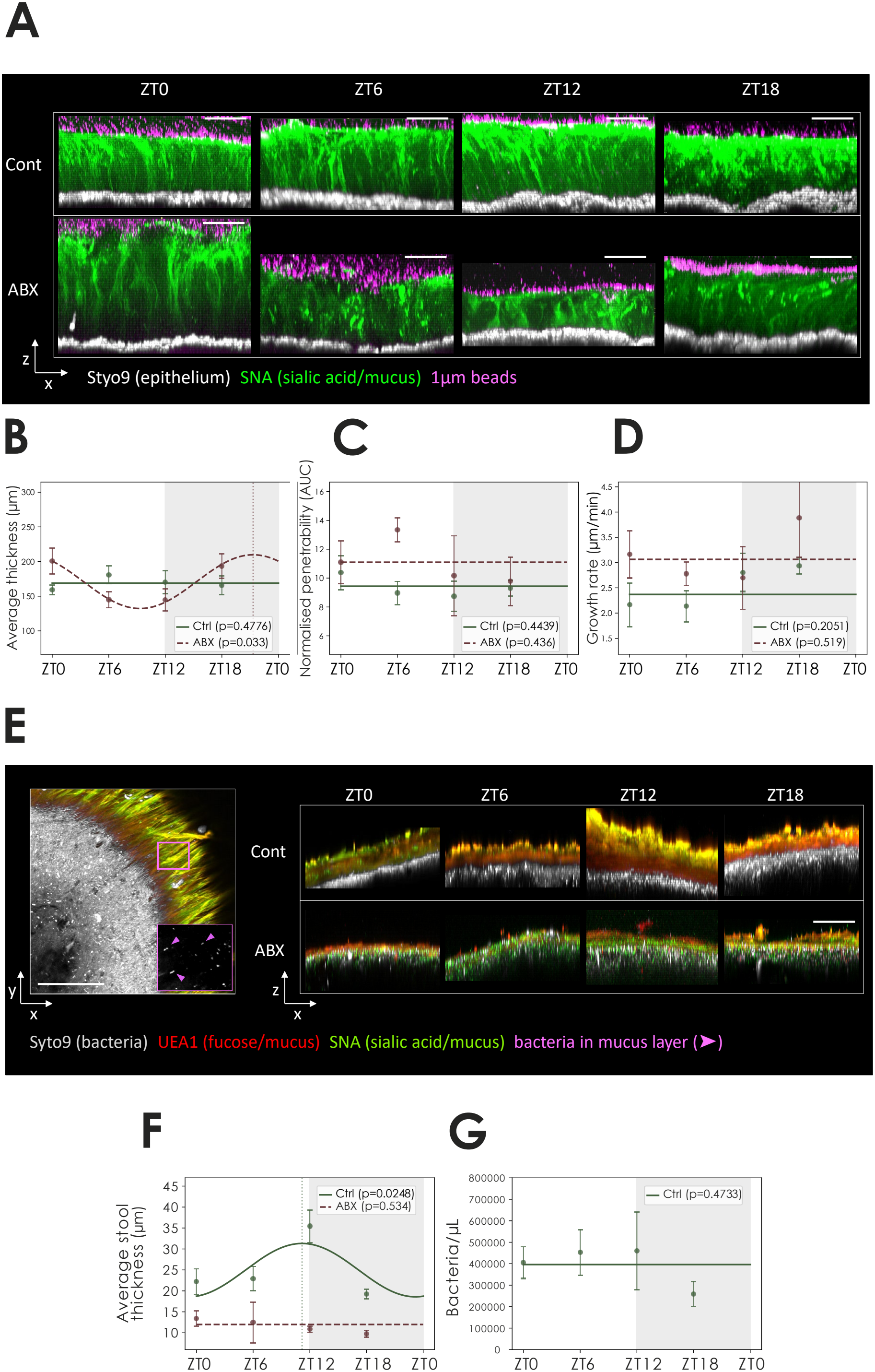
The mucus barrier exhibits microbially-modulated functional dynamics. **A)** Representative images of the tissue-adherent mucus layer across the day night cycle. **B)** Thickness of tissue associated mucus layers in control (Ctrl) and antibiotics-treated (ABX) conditions, determined using 1-µm beads and SNA lectin on a confocal microscope. (N = 4-6 mice per timepoint). **C)** Normalised penetrability of 1-µm beads through the mucus layer was calculated using confocal z-stacks in control and ABX-treated colon tissue (N = 9-15 in control conditions and 4-8 in ABX conditions). **D)** Growth rate of the tissue-associated mucus layer in ctrl and ABX conditions. (N = 8-20 in control conditions and N = 2-7 in ABX conditions). **E)** Representative images of the faecal adherent mucus layer across the day night cycle. **F)** The thickness of the stool-adherent mucus layers in ctrl and ABX mice, quantified using 1-µm beads to identify the upper mucosal surface (N = 4-15 mice for tissue measurements). **G)** The number of bacteria per µl of faecal-adherent mucus, quantified as Syto9+ cells within the mucus (N = 8-9).

As the tissue-associated mucus barrier showed little rhythmicity under normal conditions, we also examined the faecal-adherent mucus layer (Fig. 5E). Conversely, we observed diurnal rhythms in the thickness of the faecal mucus capsule in untreated mice, with these dynamics lost following antibiotic treatment, in opposition to the shift observed in the tissue-associated mucus (Fig. 5F). These faecal mucus layer dynamics match the timing described in previous histological studies; however, quantification of bacteria within the faecal mucus layer did not detect any dynamics, illustrating that mucus thickness oscillations do not necessarily link to alterations in barrier function over the diurnal period.

Combined, these observations demonstrate that the tissue and faecal-associated mucus layers are differentially regulated over the day/night cycle and in response to microbiome-dependent signals. Nonetheless, the fact that mucus barrier integrity in both compartments is largely maintained over the day/night cycle at homeostasis indicates that alterations in mucin glycosylation are likely to play a more significant role in guiding diurnal host-microbe interactions than alterations in intrinsic mucus barrier properties. ^30,31,39^

### Circadian glycan oscillations drive time-dependent susceptibility to enteric infection

Having established that rhythmic mucus glycosylation rather than barrier properties act as an important driver of diurnal microbiome dynamics, we lastly sought to examine their impact on colonisation by an intestinal pathogen that is regulated by both glycan exposure and mucus barrier function. To achieve this, we utilised *Citrobacter rodentium,* a model pathogen of the murine intestine, which colonises the epithelium of the distal colon following oral gavage. This revealed differences in the infective burden of mice over the first 24h of colonisation depending on the time of day at which they were gavaged, indicating a circadian component to initial pathogen growth *in vivo*. Specifically, mice infected at ZT12 had reduced bacterial burdens in their faeces compared to mice infected at ZT0 (Fig. 6A). As colonisation resistance is a known factor regulating *C. rodentium* infection, and the abundance of the microbiome has a circadian dynamic, we next pre-treated mice with antibiotics to deplete the microbiome at ZT0 and ZT12 before inoculation. Intriguingly, the time-dependent difference in early infection burden was maintained, indicating that this phenomenon was independent of the microbiome (Fig 6B).

**Figure 6.**
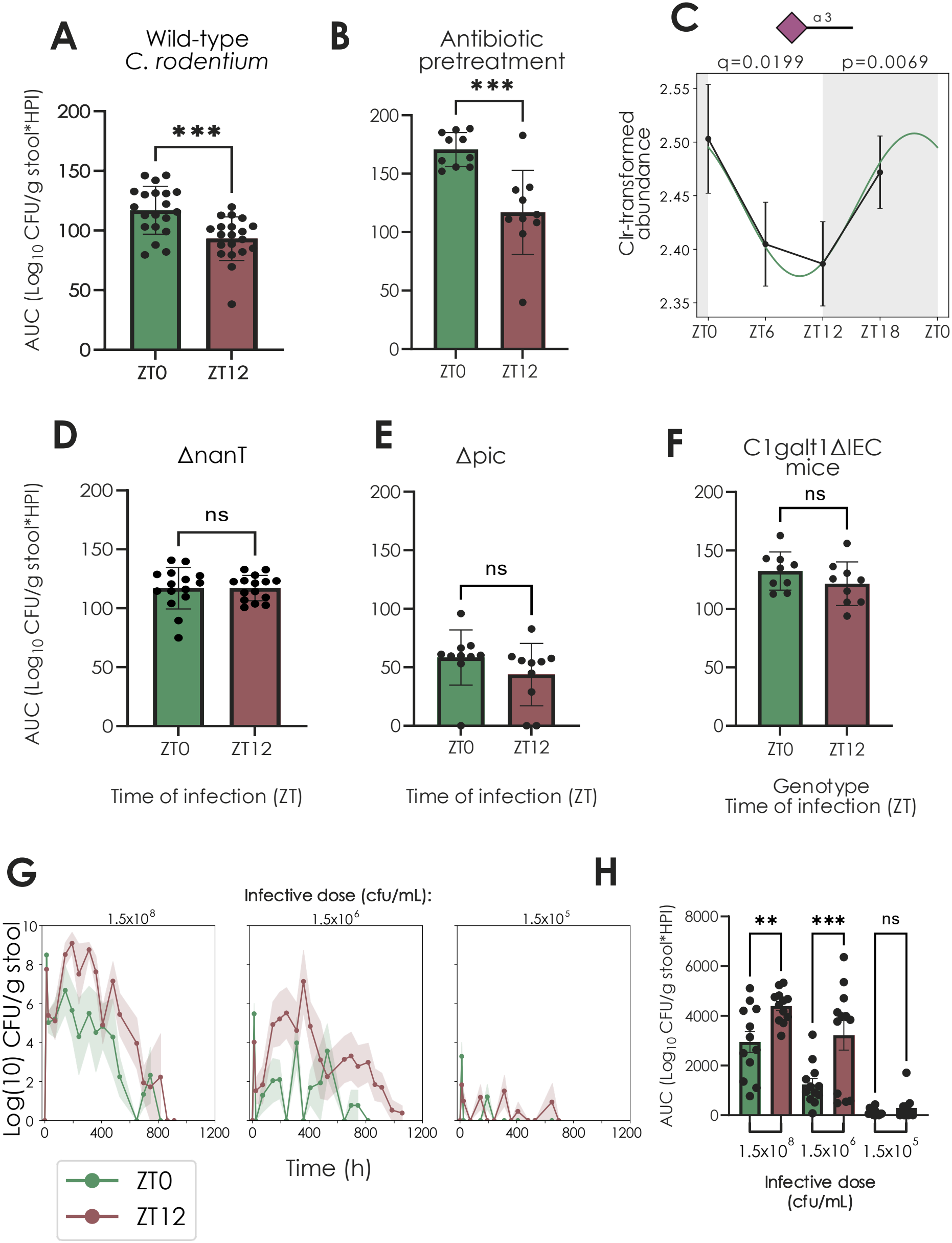
Diurnal variation in sialic acid causes time-of-day dependent susceptibility to *Citrobacter rodentium* infection. **A)** C57BL/6 mice exhibit time-of-day dependent susceptibility to *Citrobacter rodentium* (using the DBS100 strain). Shown are bar graphs with standard deviation and overlaid scatter of the individual datapoints of quantifying area under the curve measurements (of CFU/g stool * hours post infection) of *C. rodentium* (strain DBS100) infected in the morning (ZT0) or evening (ZT12). **B)** Time-of-day susceptibility persists when circadian changes in microbiome abundance are ablated with antibiotic pretreatment. **C)** Rhythmic abundance of sialylation in colonic mucins. Shown is a line plot with standard error and a cosinor model of the α2-3-linked sialic acid motif (representing the majority of sialylation in *O*-glycans). **D-F)** Time-of-day dependent infection susceptibility requires sialic acid sensing. The different panels represent mutant *C. rodentium* strains based on the DBS100 isolate: these include knockouts for the sialic acid transporter *nanT* (D) and the virulence gene *pic* (E). We also observe not time-of-day dependent susceptibility during infection with DBS100 in C1galt1^fl/fl^ Villin^Cre^ mice (F). **G-I)** Longer-term impacts of time-of-day infection differences. The AUC measurements from the entire infection course (G). Different doses of initial *C. rodentium* inoculum are shown via line plots, with 95% confidence band and bar graphs with standard error (H). While infections at ZT12 display a lower initial pathogen burden, they also tend to have a more robust long-term infection. ***p < 0.001, *p < 0.05, n.s.: not significant.

*C. rodentium* is known to utilise sialic acid as a spatial cue, driving expression of virulence factors when sialic acid concentration increases^53^ in the colon compared to other regions of the murine GI tract^54^. Our mucus glycomics data demonstrated that sialic acid was highly rhythmic, with peak abundance at ZT0 and lowest detection at ZT12 (Fig. 6C). We therefore hypothesised that mucus sialic acid content may influence the early stages of bacterial colonisation.

Sialic acid regulation of *C. rodentium* is dependent on the sialic-acid transporter *nanT.* We therefore assessed the role of sialic acid in determining early colonisation dynamics using a *ΔnanT* strain of *C. rodentium*, which is unable to import external sialic acid and switch on virulence factors regulated by sialic acid import. This knockout led to a loss of the time-of-day dependent difference in infective burden **(Fig. 6D)** evidencing the importance of sialic acid detection in early infection burden. Next, we explored the role of a sialic acid-regulated virulence factor, the SPATE family protease Pic, which *C. rodentium* uses to degrade the mucus barrier^53^. Strikingly, infection with *Δpic C. rodentium* resulted in significant decrease in both overall early colonisation and loss of time-of-day burden differences **(Fig. 6E)**, further supporting that sialic-acid dependent gene expression regulates time-of-day dependent colonisation by *C. rodentium*. We further endeavoured to determine whether host glycosylation could modulate infection susceptibility by infecting C1galt1^ΔIEC^ mice. Early infection burden analysis in these mice identified no time-of-day dependent differences between ZT0 or ZT12 infection, indicating that mucin O-glycosylation underpins the time-of-day dependent susceptibility we have observed **(Fig. 6F)**. Our primary observations were based on the first 24 hours of infection, as we hypothesised that the impact of daily glycome rhythms would be on nascent infection dynamics directly following pathogen exposure. Interestingly however, when observed for the duration of the whole infection time-course, overall bacterial loads in ZT12 infected mice were greater **(Fig. 6G, H)**, and took longer to clear, than ZT0 infected group **(Fig. 6F)** highlighting that higher initial pathogen burdens correlated with a less successful infection. Titrating the infectious dose by 100-1000 fold lower CFUs, we consistently detected the same pattern of higher initial burdens and lower long-term infection in ZT0 compared to ZT12-infected mice. We hypothesise that the temporal dynamics in mucin glycosylation are most influential in the incipient stages of infection, and early stages of infection dictate how the bacteria adapt to their host. Total gut transit time in mice is 3-5 hours, thus *C. rodentium* administered at ZT0 encounters lower sialic acid once they reach the distal colon, whereas bacteria administered at ZT12 experience increased sialic acid. We therefore hypothesise that long-term differences in infection reflect the initial concentration of sialic acid at times when *C. rodentium* is colonising the host. Mice are typically more active at ZT12 than at ZT0 which makes pathogen exposure at ZT12 more likely, therefore illustrating an evolutionary adaptation of *C*. rodentium which is calibrated to establish the highest bacterial burden at the time of most likely infection. Overall, these experiments demonstrate the role of circadian glycosylation in driving time-of-day differences in infection susceptibility.

## Discussion

We present the first map of the diurnal glycome, using the example of the colonic mucus glycome and associated multi-omics data to demonstrate that glycan and motif abundances are subject to 24-hour oscillations in a physiological context. We further evidence that this rhythmic glycome is regulated by both the host (e.g., via glycogene expression), as well as the microbes (e.g., via glycosylhydrolase activity), and present examples for either route. Finally, we exhibit the physiological relevance of the rhythmic glycome as both facilitating microbiome oscillation, which is altered in murine models of altered glycosylation; and modulating infection susceptibility, demonstrated through sialic-acid dependent dynamics of the model pathogen *Citrobacter rodentium*.

We highlight the dynamic nature of the glycome to be as widespread as the transcriptome in our analyses. This evidences the intriguing role of protein glycans in encoding contextual information, and we note that emergent dynamics are observed in motif-level analyses. It remains difficult to untangle sequence-specific glycan functions, but the relationship we have established between total sialylation and *C. rodentium* susceptibility shows that glycome-wide analyses elucidate meaningful biological information. Mucins represent a high-turnover substrate, and while we hypothesise that circadian dynamics in the glycome likely generalise to other glycoproteins, it would be interesting to explore how dynamics manifest in substrates with slower turnover, or even proteins such as integrins which are periodically endocytosed and recycled through the trans-Golgi network^55^.

As described previously, we note that phase differences between the different omics layers demonstrate the complex post-transcriptional and post-translational regulation of biological molecules, highlighting the importance of analysing multiple modalities to provide functional contextualisation^27,56^. We made use of this here to disentangle the contributions of host and microbe regulation yet caution that multi-omics analyses typically only result in correlations, which is why we have further performed interventions via genetic knockouts and microbiome perturbations.

We have investigated the interplay between the microbe and host glycosylation pathways, but we have not confirmed if these dynamics are true circadian rhythms with constant light/dark conditions or manipulated the timekeeping machinery of the host, which undoubtedly has an integral role in the intrinsic coordination of glycosylation processes. Nor have we explored the dynamics in metabolic processes which produce sugar nucleotide precursors and underpins glycan synthesis. Both of these lines of inquiry warrant future research and would complement this study’s efforts to determine the major processes driving glycome dynamics.

While we focus on the colonic mucus glycome, individual findings in the salivary glycome^19^ and neuronal cells^33^ indicate that the rhythmic glycome is not restricted to the colon. We are confident that the methodologies established by our work here will facilitate further exploration of temporal glycomics across tissues and species. We note that all our datapoints within experiments stem from different animals and argue that future studies that can sample the same individual multiple times will showcase an even more extensively rhythmic glycome with the concomitant increase in sensitivity. Further, our sampling regime of 6-hour intervals limits our ability to detect variant rhythms such as ultradian rhythms or unconventional waveforms, though we did sample two consecutive cycles which helps robustly identify 24-hour rhythms. We are therefore excited for future work to eventually unravel the full extent of the rhythmic glycome.

## Methods

### Mice

C57BL/6 mice were obtained from Taconic Denmark, and housed in groups of five. They were kept at specific pathogen-free conditions in a 12-hour light/dark cycle, with food and water provided *ad libitum*. Imported mice were acclimatised for at least two weeks before being used in experiments. Unless otherwise stated, all C57BL/6 mice were female and maintained at the University of Gothenburg. C1galt1^ΔIEC^ (C1galt1^fl/fl^/Villin-Cre)^57^, Fut2^-/-^^58^, and inducible Slc35a1^ΔIEC^ (Slc35a1^fl/fl^/Villin-Cre-Ert2)^59^ were bred and maintained at the University of Gothenburg on a C57BL/6 background. Germ-free mice were housed at the VIB-Ugent Center for Inflammation Research, in positive-pressure flexible film isolators and transferred to individually ventilated Isocage-P-cages one week before sample collection commenced. Germ-free animals were derived from a C57BL/6J background.

### Sample collection

Sample collection was performed under white-light during light-phase, and red light during dark-phase. The mid and distal colons of mice were excised before being flushed with PBS, and the most proximal faecal pellet was collected for faecal-microbiome analysis. A 1 cm section of colonic tissue was taken from the distal end for mucosal-microbiome analysis. The remaining colonic tissue was opened longitudinally, pinned to a silicone plate and colonic mucus gel was collected by gently by running a spatula along the luminal surface. The remaining tissue section was cut in half, the distal half stored in TRIzol for RNA sequencing, and the remaining tissue used for proteomics analysis if conducted. All samples were immediately snap-frozen in liquid nitrogen and stored at –80 °C.

### Antibiotics treatment

Antibiotics were administered in drinking water. Mice were acclimatised to antibiotics for 1week on a 5% (w/v) sucrose solution containing 1 g/L of Neomycin, 1 g/L Ampicillin, 1 g/L Vancomycin, and 0.25 g/L metronidazole before being switched to an equivalent antibiotic solution containing 0.5 g/L metronidazole. Mice were administered the strong antibiotic cocktail for at least one week before experiments commenced.

### Preparation of *Citrobacter rodentium* inoculum and infection

The streptomycin-resistant strain of *C. rodentium* DBS100 was used for infection experiments. DBS100 ΔnanT and DBS100 Δpic strains were kindly provided by Bruce A. Vallance (University of British Columbia). Infection inoculum was prepared by culturing bacteria for 16 hours in LB broth at 37 °C in a shaking incubator. Mice were orally gavaged with 200 µL of the inoculum at either ZT0 or ZT12. For bacterial quantification, faecal pellets were collected from infected mice at ZT0 and ZT12 for the first 24 hours following infection, and at ZT6 thereafter. Faecal pellets were weighed, homogenised in sterile PBS, and then plated in serial dilution on a 0.5x MacConkey agar plate containing 100 µg/mL of streptomycin. Plates were incubated at 37 °C overnight before colony forming units were counted to determine initial concentration.

### Glycomics identification and quantitation

Intestinal mouse *O*-glycans in this study were identified by manual evaluation of MS^2^ and MS^3^ experiments of the most abundant glycans with up to two charged groups from a pooled sample from control mice, as well as few selected samples from core 1 knockout, germ-free, and antibiotics-treated mice. Interpretation was aided by comparing MS^2^ spectra to published reference spectra compiled in a public database UniCarb-DB (expasy.org) and to spectra compiled in-house. Glycan peak picking and quantitation was performed with ’manual supervision’ in Skyline (https://skyline.ms/). For the controls, germ-free, and antibiotics-treated mice, the transition list (glycan ’search’ list) was composed of 83 *O*-glycans defined by a retention time window. The core 1 knockout mice transition list was composed of an additional 21 *O*-glycans, due to the increased presence of core 3 and core 4 type glycans in these mice. The first two isotopic peaks of the mono- and doubly charged deprotonated and bicarbonate adduct ions ([M-H]^-^, ([M-2H]^2-^, [M+HCO_3_]^-^, and [M-H+HCO_3_]^2-^ were included. Skyline integrations were occasionally adjusted manually, for instance by inspection of the isotopic peak patterns. 24 glycans could not be sequenced and were listed as their monosaccharide composition. Due to the presence of multiple glycoforms with the same mass and undistinguishable MS^2^ spectra, the area counts for some larger glycans were combined as one peak.

Data processing used glycowork functions (v1.10.1)^60^, with imputation via a MissForest random forest model starting from timepoint medians, followed by re-normalization. For full sequences, glycans were only kept in the analysis if they contained non-zero values in at least 25% of all samples in an experiment. Motifs were quantified prior to compositional data transformations^28^, via the *glycowork.motif.annotate.quantify_motifs* function^61^, using the “known” and “exhaustive” feature subsets. For each glycomics dataset (sequences as well as motifs), we tested whether the geometric mean itself exhibited rhythmicity via a cosinor model. If yes, a stable basis for additive log-ratio (ALR) transformation from the five least rhythmic glycans/motifs was constructed (lowest F-score from a cosinor model). If not, we used the centred log-ratio (CLR) transformation, since ALR excludes the features used for the basis from analysis.

### RNA extraction

Colonic tissue was excised and placed in 1 mL of TRIzol reagent (Invitrogen) and immediately frozen with dry ice during dissection, before being stored at –80°C until RNA extraction. Total RNA from intestinal tissue was isolated by homogenising tissue samples in a MP FastPrep-24 at a speed of 4 for 30 seconds followed by incubating tubes in ice for one minute. This was repeated until tissue was completely homogenised. 250 μL of chloroform was added to tubes which were gently mixed before incubating for two minutes at RT and then two minutes on ice. Samples were then centrifuged at 500xg for 15 minutes at 4°C until a phase separation occurred. The supernatant was collected into an RNAse-free Eppendorf tube and diluted with an equal volume of isopropanol. Samples were incubated at –20°C for 10 minutes, before being centrifuged at 12000xg for one minute. Supernatants were discarded, and pellets resuspended in 1 mL of 70% ethanol. Samples were again spun at 12000xg, supernatants discarded and pellets resuspended in ethanol, which was repeated three times before resuspending pellets in 100 μL of RNAse-free ddH20. To determine RNA concentration and quality a Nanodrop ND-1000 spectrophotometer was used. RNA samples were stored at –80°C until further analysis.

### RNA sequencing and gene expression quantification

RNA-seq library preparation, sequencing and primary bioinformatic processing were performed by Novogene. Polyadenylated mRNA was enriched from total RNA using oligo(dT)-conjugated magnetic beads, fragmented and reverse-transcribed using random hexamer primers. Following second-strand cDNA synthesis, libraries were prepared by end repair, A-tailing, adapter ligation, size selection, PCR amplification and purification. Libraries were quantified using Qubit fluorometry and quantitative PCR, assessed for fragment size distribution using a Bioanalyzer, and sequenced on an Illumina platform to generate 150 bp paired-end reads. Raw sequencing reads containing adapter sequences, >10% ambiguous nucleotides or >50% low-quality bases (Phred score <5) were removed. Quality-filtered reads were aligned to the *Mus musculus* reference genome (GRCm38/mm10) using HISAT2 (v2.2.1). Reads were assigned to annotated genes using featureCounts (v2.1.1) to generate raw gene-level count matrices.

### Microbiota DNA extraction and 16S rRNA quantification

Faecal and mucus-associated DNA was extracted using QIAmp PowerFecal Pro kits (Qiagen) with 4x rounds of 5 m/s bead beating for 30s using a Fast-Prep system (MPBio). Prior to extraction, mucus was isolated from whole tissue by incubation in 10 mM Dithiothreitol (DTT) solution for 30 minutes at 37 °C followed by gently running tissue against the side of an Eppendorf tube and removing the tissue. For absolute quantification of bacteria, 16S rRNA gene copy numbers were quantified by qPCR SsoFast EvaGreen Supermix (Bio-Rad) with 0.3 µM universal 16S primers 962f (AAACTCAAAKGAATTGACGG) and 1062r (CTCACRRCACGAGCTGAC). Reactions were performed and quantified using a CFX96 platform (Bio-Rad). Absolute bacterial 16S copy number was quantified using standard curves of 16S amplicons isolated from *E. coli*. Data was normalised to initial sample mass.

### 16S rRNA gene sequencing

Amplicon library preparation, sequencing and initial bioinformatic processing were performed by Novogene. The V3–V4 hypervariable regions of the bacterial 16S rRNA gene were amplified using barcoded primers (forward: 5′-CCTAYGGGRBGCASCAG-3′; reverse: 5′-GGACTACNNGGGTATCTAAT-3′). PCR products were size-selected by 2% agarose gel electrophoresis, pooled in equal amounts, end-repaired, A-tailed and ligated to Illumina sequencing adapters. Libraries were quantified using Qubit fluorometry and quantitative PCR, assessed for fragment size distribution using a Bioanalyzer, and sequenced on an Illumina platform to generate 250 bp paired-end reads. Raw reads were processed using Cutadapt (v3.3)^62^, merged using FLASH (v1.2.11)^63^ and quality-filtered using fastp (v0.23.1)^64^. Chimeric sequences were removed using VSEARCH (v2.16.0)^65^, and amplicon sequence variants (ASVs) were inferred using DADA2 within QIIME 2^66^ (v2022.2). Taxonomic classification of ASVs was performed using the QIIME 2 classify-sklearn naïve Bayes classifier against the SILVA reference database (v138.1)^67^.

### Shotgun metagenomic sequencing, genome reconstruction and functional annotation

Shotgun metagenomic sequencing and metagenome construction were performed by Novogene. Genomic DNA was fragmented, end-repaired, A-tailed and ligated to sequencing adapters prior to library preparation and paired-end Illumina sequencing. Raw sequencing reads were quality-filtered using fastp (v0.23.1), and host-derived sequences were removed by alignment to the *Mus musculus* genome using Bowtie2 (v2.5.4)^68^. Quality-filtered reads from individual samples were assembled de novo using MEGAHIT (v1.2.9)^69^. Genome binning was performed independently for each sample using MetaWRAP (v1.3.2)^70^, incorporating MetaBAT2^71^, MaxBin2^72^ and CONCOCT^73^. The resulting bins were integrated and refined using the MetaWRAP bin refinement module. Genome completeness and contamination were assessed using CheckM^74^ and refined bins were dereplicated across samples using dRep (v3.5.0)^75^ at an average nucleotide identity (ANI) threshold of 95%. Taxonomic classification of the resulting metagenome-assembled genomes (MAGs) was performed using GTDB-Tk (v2.4.0)^76^.

Protein-coding genes were predicted using Prokka^77^ and carbohydrate-active enzymes (CAZymes) were annotated from predicted protein sequences using dbCAN (v5.1.2)^48^. CAZyme annotations were generated using hidden Markov model-based CAZyme family identification (dbCAN-HMM), subfamily-level annotation (dbCAN-sub) and sequence similarity searches against the CAZy database using DIAMOND^78^. For subsequent comparative analyses of selected MAGs, annotations supported by at least two methods were retained. Putative sulfatases were classified using SulfAtlas^79^ subfamily annotations, retaining hits with an alignment coverage of ≥70% and an independent E-value of ≤10⁻¹⁰.

### Identification of 16S rRNA sequence variants in metagenomic data

To identify genomic representatives of specific ASVs, sequences were aligned against faecal metagenomic assemblies using BLASTn^80^ (≥97% identity and ≥90% query coverage). Matching contigs were traced through the original binning and refinement outputs, and corresponding dereplicated MAGs were identified using FastANI^81^ and GTDB taxonomic classifications^82^.

To investigate the genomic origin of unbinned ASV-containing contigs, shotgun reads from all eight samples were quality-filtered using fastp and aligned against a common assembly containing exact matches to target ASVs using Bowtie2 (v2.5.5). Contig coverage was calculated, followed by differential-coverage binning using MetaBAT2 (v2.18; minimum contig length 2,500 bp). Associations between ASV-containing contigs and genome bins were assessed by Pearson correlation of log2 transformed contig and median bin coverage across all samples. Candidate bins were matched to existing MAGs using FastANI.

Physical linkage between ASV-containing contigs and candidate bins was assessed using paired-end read alignments. Links were evaluated based on mapping quality (≥20), mapping outside 16S rRNA gene boundaries predicted by Barrnap (v1.10.5)^83^ and alignment geometry consistent with insert-size distribution. Candidate genomic representatives were selected by integrating sequence identity, ANI, differential-coverage and physical linkage evidence.

### *Ex vivo* mucus analyses

Tissue-associated mucus barrier properties (thickness, penetrability and growth rate) were assessed using previously described *ex vivo* methods^52^. Briefly, colonic tissue was excised, flushed of faeces, and opened longitudinally before being mounted in a horizontal Ussing-like perfusion system that allows direct access to the mucosal side of the tissue. Faecal mucus barrier properties (thickness and quantification of bacteria within the mucus layer) were assessed using a related approach by first mounting freshly flushed faeces on a microscope slide between a lower adhesive putty base and an upper silicon grease coated imaging chamber, allowing staining and imaging of the exposed faecal surface.

For both tissue and stool mucus analysis, chamber-mounted samples were imaged by confocal microscopy. Tissue samples were overlaid with Krebs buffer containing Syto9 cell dye (12.5 µM, ThermoFisher Scientific), 1 µm blue Fluospheres (1:20, ThermoFisher Scientific), Ulex Europaeus Agglutinin I (UEA I) DyLight 649-conjugated lectin (25 µg/ml, VectorLabs) and Sambucus Nigra Cy3-conjugated lectin (25 µg/ml, VectorLabs) for 10 minutes, after which excess reagents were washed away and replaced by fresh buffer. Faecal samples were stained using the same reagents but omitting the Fluospheres. Cells (epithelium and bacteria), lectins and fluorospheres were imaged by acquiring confocal z-stacks using either an LSM700 or LSM900 laser scanning confocal microscope platform, equipped with a 20x water-immersion objective, 405/488/555/639-nm lasers and Zen acquisition software (Carl Zeiss). Fluorescent signals were mapped using Imaris software (Oxford Instruments) and spatial data were extracted. For tissue-associated mucus, thickness and penetrability (barrier function) were quantified by analysing Fluosphere-epithelium distributions within the mucus layer as previously described^84^. For faecal-associated mucus, thickness was quantified using volumetric data based on mapping of lectin staining. Bacterial cells within the mucus layer (barrier function) were quantified and normalised to mucus volume in each image.

For tissue mucus growth rate analysis, the mucus surface was visualised using black 10-µm microbeads (Polybead). The thickness was determined by measuring the distance between the surface of the mucus and epithelium using a micropipette linked to a micrometre device (Mitotoyo). The difference in thickness at t=0, t=15mins, and t=30mins was used to determine growth rate.

### Circadian analysis

Individual dataset processing steps are detailed above. All circadian analyses were performed on these processed data using dryR (version 1.0.0)^27^. Specifically, we used *drylm* for continuous data (glycomics, microbiome after compositional data transformation^28^; BICW > 0.5 to assess whether a feature is rhythmic) and *dryseq* for count-based data (transcriptomics; p_adj_ < 0.05 to assess whether a feature is rhythmic). For differential rhythmicity analyses, we used the *drylm* 5-model selection (arrythmic, loss, gain, same, change). For glycan motif analysis, since motifs are biosynthetically dependent and partly overlapping, we calculated priors for dryR by constructing a directed acyclic graph (DAG) of identified motifs via *glycowork.motif.annotate.get_motif_dag* and assigned motif families exhibiting phase coherence a higher prior.

### Statistical analysis

All glycan-related analyses were conducted using glycowork (version 1.10.1). Comparing two groups was done via two-tailed Welch’s t-tests. Comparing more than two groups was done via one-way ANOVA with Tukey’s multiple comparison test. In all cases, significance was defined as p < 0.05. All multiple testing was corrected with the Benjamini-Hochberg procedure. All statistical testing has been done in Python 3.12.6 using the statsmodels package (version 0.14.6) and the scipy package (version 1.16.0) as well as in R 4.6.0 using the dryR package (version 1.0.0)^27^ .

## Data availability

The glycomics MS raw files have been deposited in the GlycoPOST database under https://glycopost.glycosmos.org/preview/16492247676ad1f01584866 (pin code: 2950). Proteomics raw files have been deposited to the ProteomeXchange Consortium (http://proteomecentral.proteomexchange.org) via the PRIDE partner repository under the dataset identifiers XXX. RNA sequencing, 16S rRNA gene amplicon sequencing and metagenomics sequencing raw files can be found at GEO under the ID XXX.

## Acknowledgement

This work was funded by a Branco Weiss Fellowship – Society in Science awarded to D.B., by the Knut and Alice Wallenberg Foundation (to D.B. and G.M.H.B.), the IngaBritt and Arne Lundberg Research Foundation (to D.B. and G.M.H.B), the Mizutani Foundation for Glycoscience (awarded to A.R.B.), the Swedish Foundation for Strategic Research (to D.B.), and the University of Gothenburg, Sweden. We thank SciLifeLab and BioMS, funded by the Swedish Research Council, for providing financial support to the Proteomics Core Facility, Sahlgrenska Academy.

We would like to acknowledge: David J Thornton and Laura Campbell for constructive discussions, Lars Vereecke and Vanessa Andries for kindly facilitating germ-free experiments, and Chunsheng Jin for assistance with preparing and interpreting glycomics analyses.

## Contributions

G.B., D.B. conceptualization; A.R.B conducted experiments; A.R.B., D.B., G.B. Formal analysis; A.R.B., D.B., G.B. writing-original draft; A.R.B., M.V.S., S.v.D.P., L.V.A., K.T.H., C.J., D.B., G.B. writing-review and editing; A.R.B., D.B., G.B. visualization; D.B., G.B. supervision; A.R.B., D.B., G.B. funding acquisition; M.V.S. assisted with infection experiments, S.v.D.P. contributed intellectually, K.T.H and C.J. conducted glycomics analysis, L.V.A. assisted with interpretation.

