## Supplemental Figures for "Diurnal glycome dynamics in mucus dictate microbiome rhythms and infection susceptibility"

*Corresponding author; email: daniel.bojar@gu.se, george.birchenough@gu.se

### Supplementary Figures

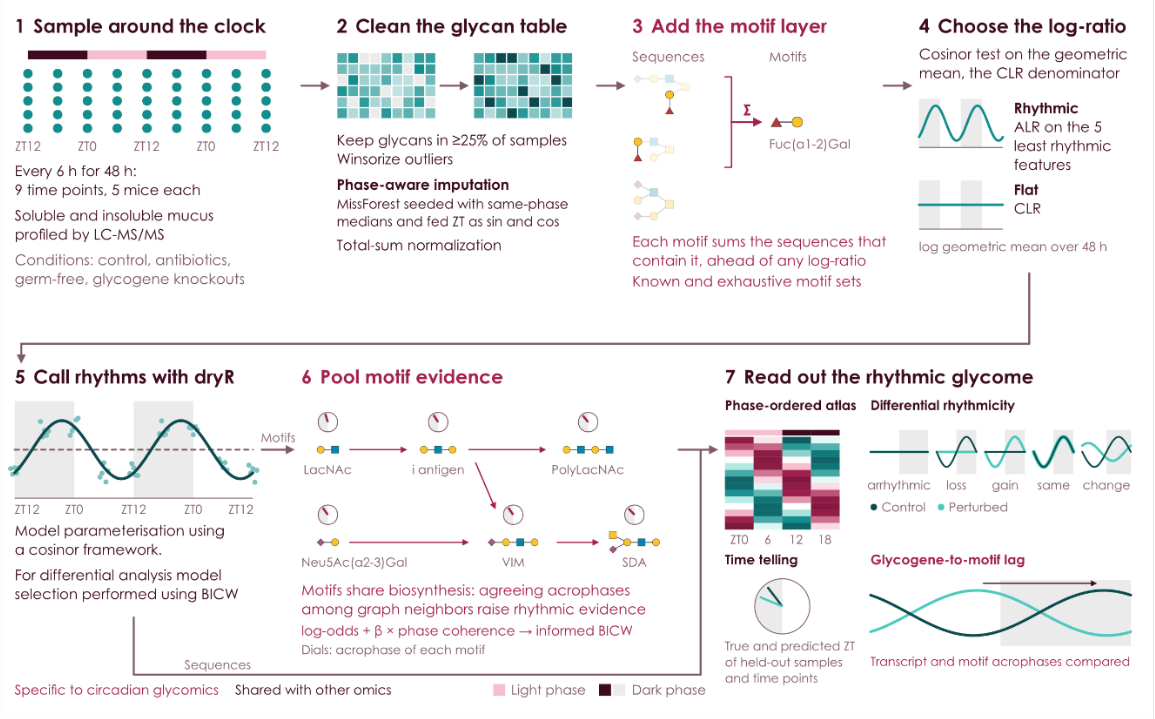



**Fig. S1 schematics of circadian analytical platform for glycomics analysis. A)** Glycome motifs are calculated using the abundance of each sequence where the motif (substructure) occurs, multiplied by the number of times per sequence each motif occurs. **B)** A flowchart detailing each analytical step in our pipeline for the detection of rhythmicity in glycan sequences and motifs.

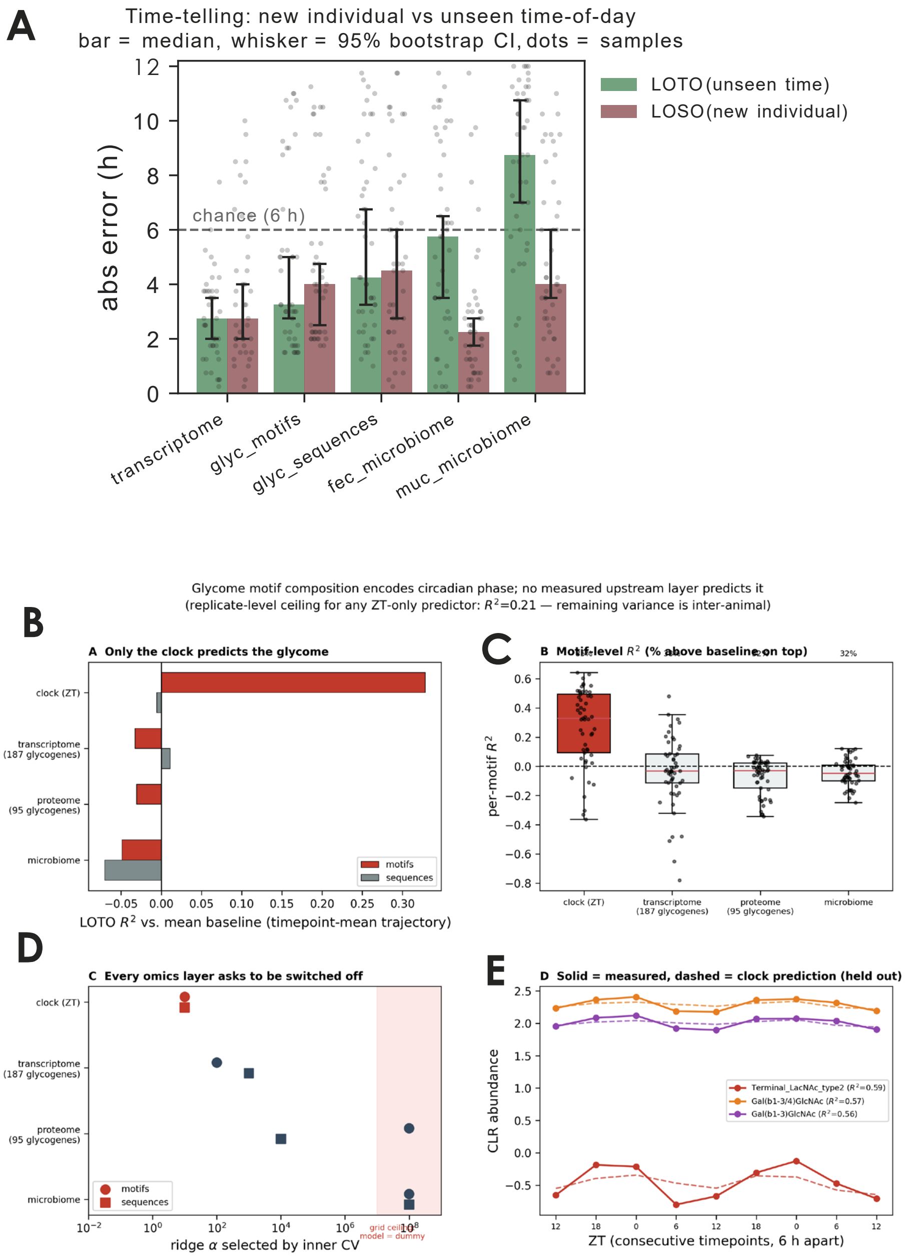


**Figure S2. Glycan motifs encode circadian phase but cannot readily be predicted by upstream omics layers. A)** The glycome tells circadian time. Shown is the median absolute error of a per-layer cosinor molecular-timetable predictor (doi: 10.1073/pnas.2308114120) recovering each held-out sample’s time-of-day, under leave-one-sample-out (LOSO, new individual) and the stricter leave-one-timepoint-out (LOTO, unseen time-of-day). The dashed line marks the 6 h error expected by chance **B)** Median leave-one-timepoint-out variance-explained from ridge regression, relative to a mean-only baseline, for predicting timepoint-mean trajectories of glycan sequences (ALR, grey) or motifs (CLR, red) from circadian time (clock; cos/sin of ZT), the glycogene-restricted transcriptome (187 genes), the glycogene-restricted proteome (95 proteins), or the mucosal microbiome. Only the clock exceeds baseline, and only for motifs ($R^2 = 0.33$); every omics layer falls at or below it, and sequences are unpredictable by any predictor. **C)** Per-motif $R^2$ underlying the motif bars in A, with the percentage of motifs exceeding baseline above each box; the clock is positive for 84% of motifs, the omics layers for $\leq 39\%$. **D)** Ridge penalty $\alpha$ selected by nested cross-validation. For every omics layer $\alpha$ is driven to the top of the search grid (shaded), where coefficients are shrunk to zero and the model reduces to the mean baseline, whereas the clock retains an interior $\alpha \approx 10$. **E)** The three best-predicted motifs, measured (solid) versus predicted from ZT alone at held-out timepoints (dashed), across two 24 h cycles. All models were trained on control samples ($n = 41$ across nine timepoints).

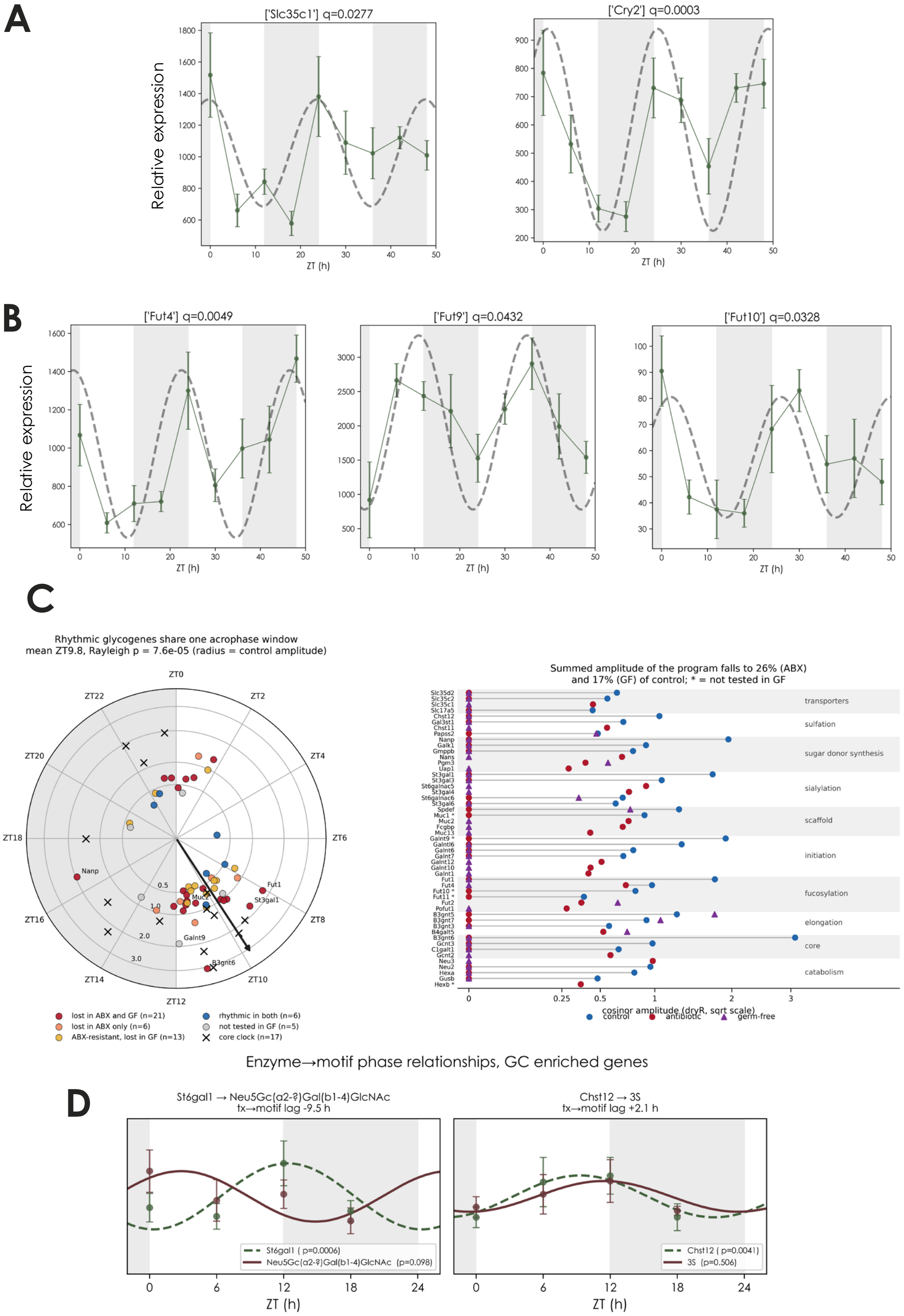


**Figure S3. Glycome dynamics at homeostasis evidence glycosylation machinery is integrated with the molecular clock. A)** Murine *Slc35c1* and *Cry2* transcript expression are both rhythmic and in-phase, in humans SLC35C1 and CRY2 are predicted to share a promoter. **B)** Fucosyltransferases *Fut4, Fut9* and *Fut10* all show rhythmic expression, each with different phase. **C)** The phase of glycogene transcripts largely align with circadian transcription factors, and the amplitudes of these dynamics are altered upon microbial depletion. **D)** The phase-relationships of oscillating glycosyltransferase transcripts and their cognate motifs.

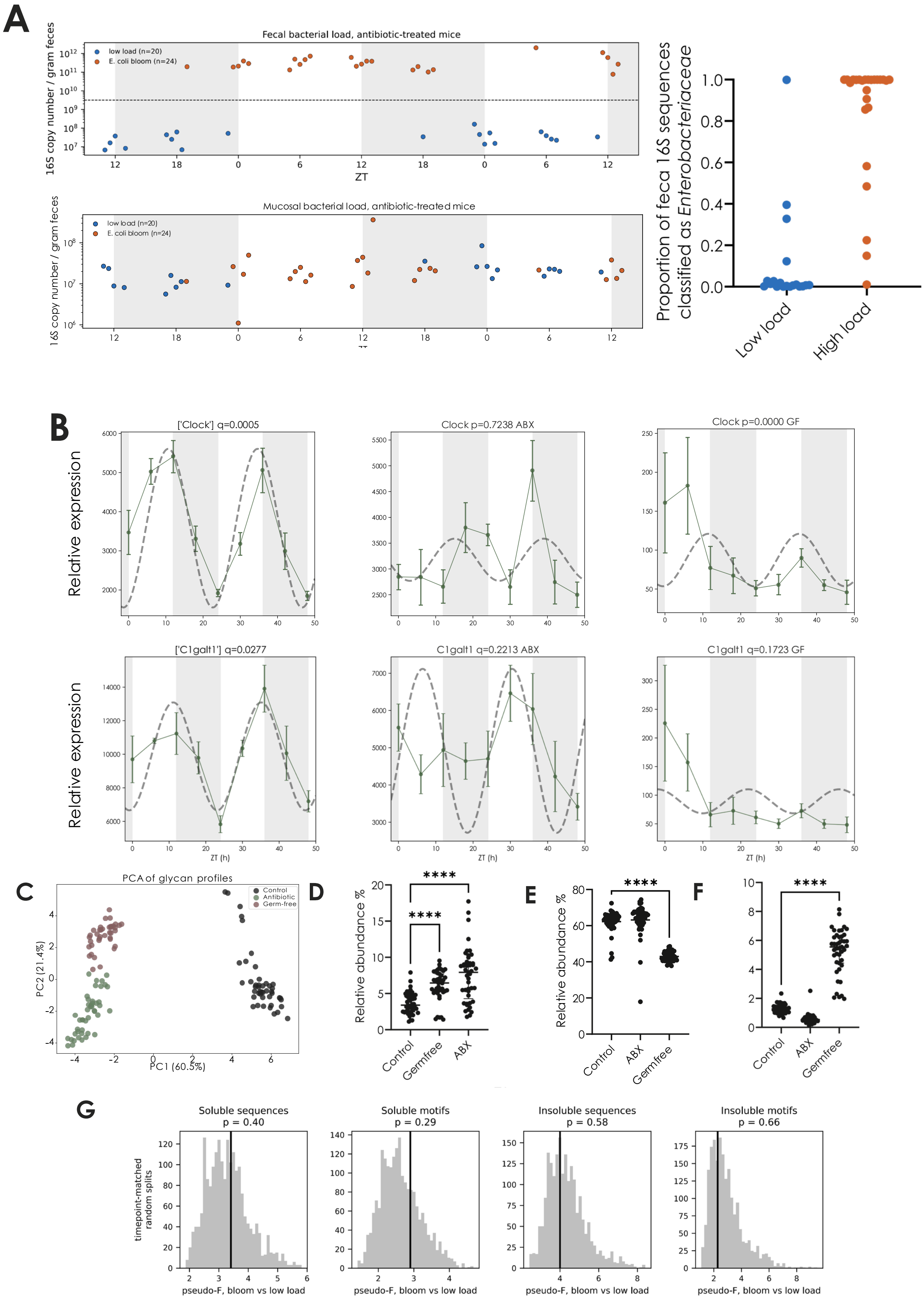


**Figure S4. Microbiome depletion altered clock dynamics and the glycome composition. A)** The number of total 16S rRNA genes detected in the faeces and mucus of mice treated with VNAM antibiotics, and the number of fecal 16S sequences that were classified as *Escherichia.*

Samples in the faecal compartment have been coloured to indicate low (blue) or high (orange) bacterial burden. **B)** *Clock* and *C1galt1* transcript dynamics are altered in both antibiotic-treated and germ-free conditions. **C)** The relative abundance of PolyLacNAc in the mucus increases in ABX and GF conditions. **D)** Core 2 decreases in GF conditions and **E)** Core 4 increases in GF conditions. **F)** The high and low load glycomes are not more distinct than random splits of all samples, indicating there is no systemic difference in the glycomes of high load vs. low load sample.

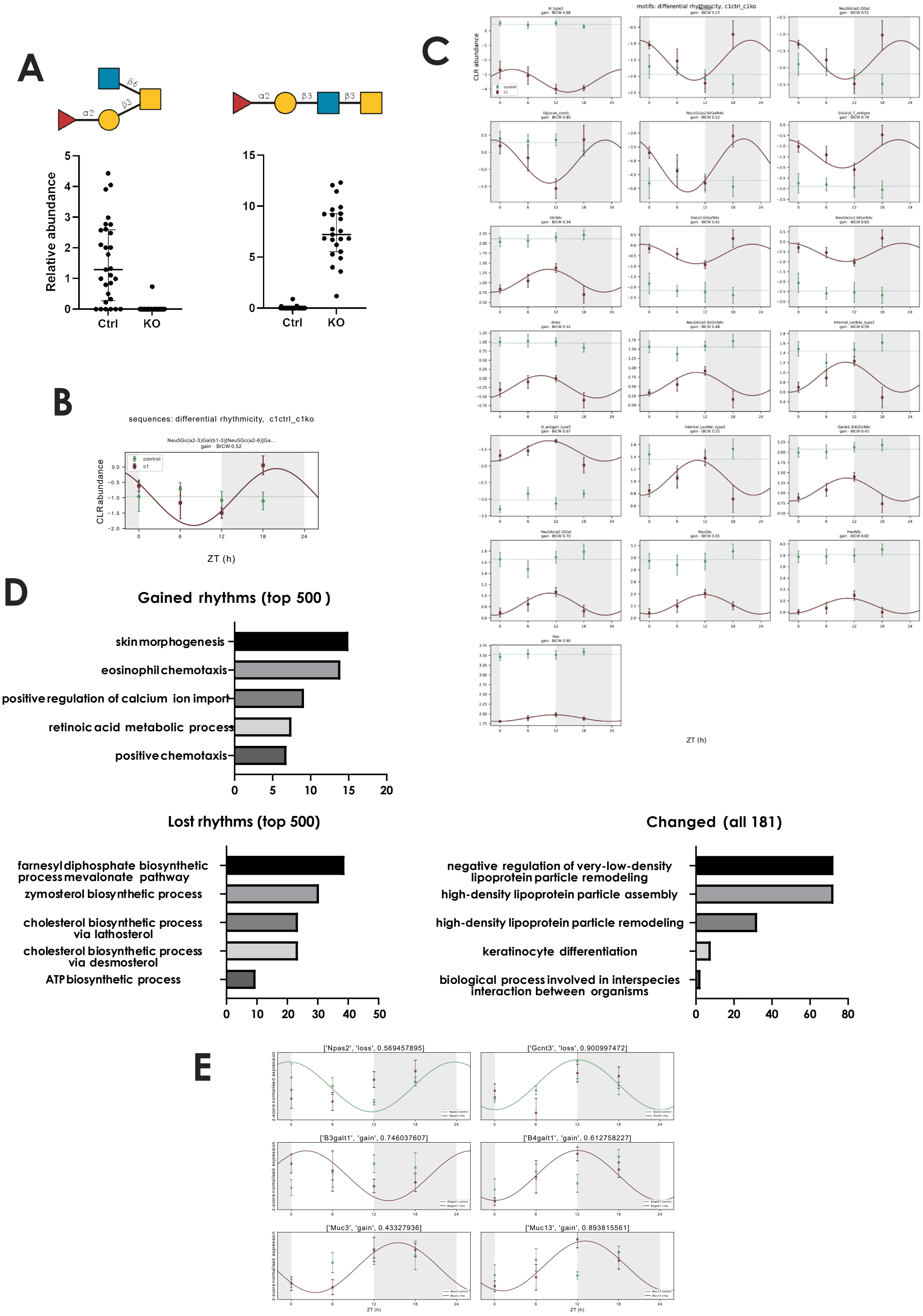


**Figure S5. C1galt1$^{fl/fl}$-Villin$^{Cre}$ mice show extensive glycome restructuring and metabolic shifts. A)** Representative glycan sequences showing have the relative abundance of two isomers change in C1galt1$^{fl/fl}$ (WT) mice compared to C1galt1$^{fl/fl}$-Villin$^{Cre}$ (KO) mice. **B)** A single glycan sequence was differentially rhythmic in the mucus glycome of WT and KO mice. **C)** Twenty glycan motifs were differentially rhythmic in the mucus glycome of WT ad KO mice. **D)** A gene ontology enrichment analysis of the most differentially rhythmic transcripts. **E)** Representative plots exhibiting differential rhythmicity of selected clock and glycogene transcripts in C1galt1fl/fl VillinCre+ and C1galt1fl/fl VillinCre- mice.

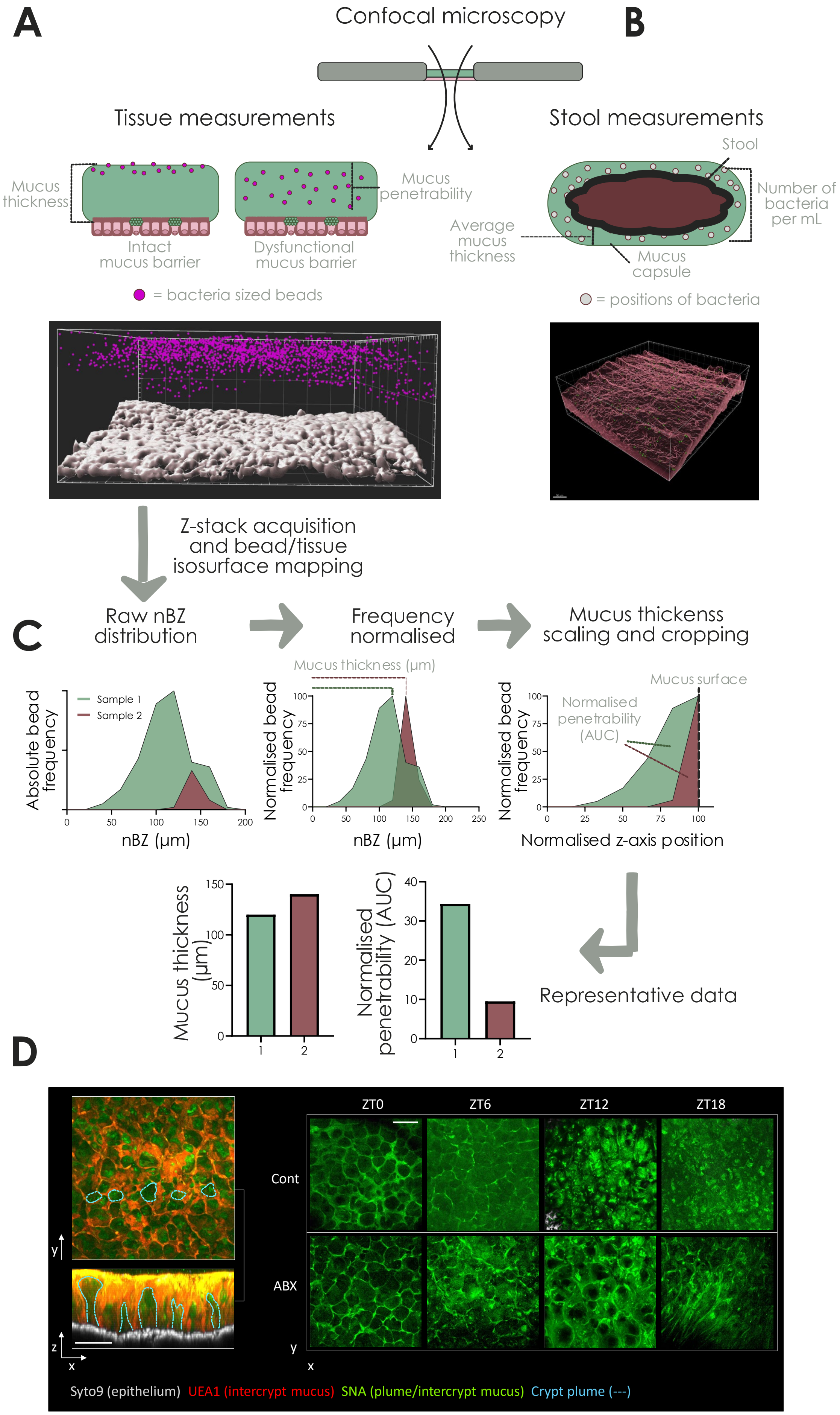

A
B
Confocal microscopy
Tissue measurements
Mucus thickness
Intact mucus barrier
Dysfunctional mucus barrier
Mucus penetrability
= bacteria sized beads
Stool measurements
Stool
Number of bacteria per mL
Average mucus thickness
Mucus capsule
= positions of bacteria
Z-stack acquisition and bead/tissue isosurface mapping
C
Raw nBZ distribution
Frequency normalised
Mucus thickenss scaling and cropping
Absolute bead frequency
Sample 1
Sample 2
0 50 100 150 200
nBZ (µm)
Mucus thickness (µm)
Normalised bead frequency
100 75 50 25 0
0 50 100 150 200 250
nBZ (µm)
Mucus surface
Normalised penetrability (AUC)
Normalised bead frequency
100 75 50 25 0
0 25 50 75 100
Normalised z-axis position
Mucus thickness (µm)
150 100 50 0
1 2
Normalised penetrability (AUC)
40 30 20 10 0
1 2
Representative data
D
ZT0 ZT6 ZT12 ZT18
Cont
ABX
y
z
x
y
x
Syto9 (epithelium)
UEA1 (intercrypt mucus)
SNA (plume/intercrypt mucus)
Crypt plume (---)

**Figure S6. A schematic representation of the *ex vivo* imaging system used to quantify mucus thickness, and penetrability. A)** A diagram of the chamber imaging system, with fluorescent beads that are used to determine penetrability, and a representative image of the mapped tissue surface generated using IMARIS software. **B)** A diagram of an imaged stool pellet with Syto9 dye used to identify bacterial positions, and a representative z-stack showing how mucus gel thickness and bacterial numbers are calculated using IMARIS software. **C)** A overview of the pipeline for analysing thickness and penetrability from bead positions within the tissue imaging z-stack. **D)** Representative images of SNA staining in the tissue associated mucus gel. SNA primarily localises to the intercrypt regions during the light phase (ZT6) and to the crypt plumes during the dark phase (ZT18).
